# EphB4 induces IGF1R degradation and skeletal muscle atrophy in obesity

**DOI:** 10.64898/2026.12.07.771811

**Authors:** Caiyi Xing, Shuning Wang, Xingfeng Liu, Shengying Gu, Hanwen Li, Dejin Lu, Xiuyu Ji, Shaocong Hou, Lijuan Kong, Qian Jiang, Wenjia Fan, Linyuan Zhu, Yanjun Wan, Wanhong Li, Chunxiao Ma, Qijin Zhao, Bing Cui, Zhuo-Xian Meng, Pingping Li

**Author notes:** Corresponding author: Xingfeng Liu, Zhuo-Xian Meng, Pingping Li; e-mail: Pingping Li, Zhuo-Xian Meng, Xingfeng Liu. Authors contributed equally to this work (Caiyi Xing, Shuning Wang, Xingfeng Liu).

## Abstract

Obesity induces skeletal muscle atrophy and dysfunction, yet the underlying mechanism remains incompletely understood. Here, we show that skeletal muscle Eph receptor B4 (EphB4) expression correlates positively with obesity in both mice and humans and inversely with exercise. Skeletal muscle-specific EphB4 knockout mice display increased muscle mass, a higher proportion of oxidative fibers, and enhanced grip strength, running capacity, and insulin sensitivity. Mechanistically, EphB4 directly interacts with the IGF1 receptor (IGF1R), and this interaction is strengthened upon co-stimulation with insulin and IGF1. This binding promotes lysosomal degradation of IGF1R, thereby attenuating PGC1α and mTOR signaling and impairing mitochondrial function and protein synthesis. In addition, pharmacological inhibition of EphB4 improves muscle function and reverses semaglutide-induced muscle loss and functional impairment in obese mice. Our findings identify EphB4 as a novel IGF1R co-receptor that drives obesity-associated muscle atrophy, highlighting its potential as a therapeutic target.

**Highlights:**

1. Skeletal muscle EphB4 expression correlates positively with obesity and inversely with exercise training.
2. Muscle-specific *EphB4* deletion increases muscle mass and improves muscle function.
3. EphB4 binds IGF1R to promote its lysosomal degradation, which impairs mitochondrial function and protein synthesis; this interaction is further enhanced by hyperinsulinemia.
4. Pharmacological EphB4 inhibition reverses semaglutide-induced muscle wasting and functional decline.

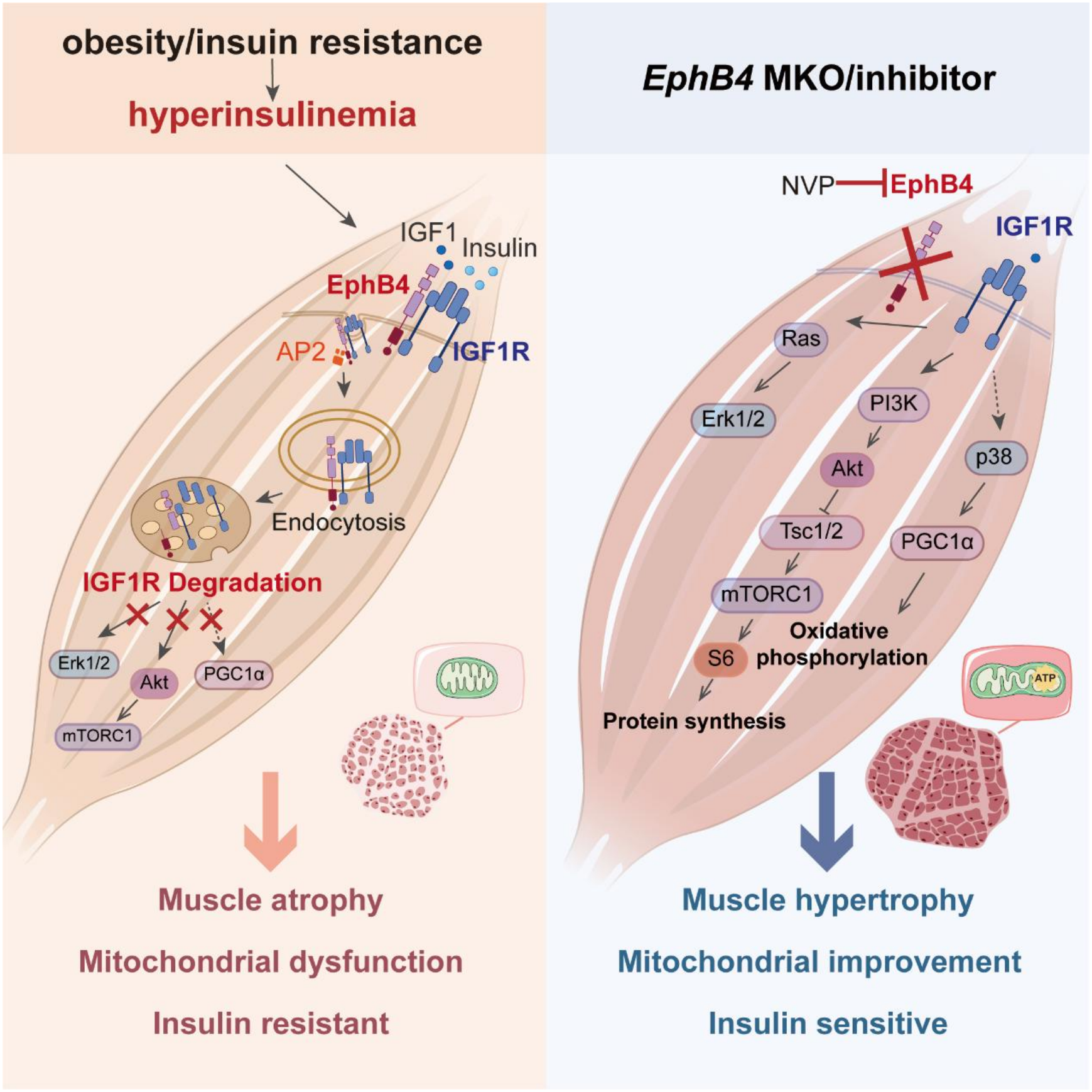

## Introduction

Skeletal muscle, a core tissue for nutrient storage, metabolism and locomotion, is critical for physical activity and health(Smith et al., 2023). It accounts for 40% of body weight and contains about 50-75% of the total protein in a healthy human(Frontera and Ochala, 2015). Skeletal muscle atrophy, a condition characterized by the loss of muscle mass and strength, is a common complication of obesity, aging, and metabolic disorders, and is recognized as a contributor to impaired exercise capacity and reduced quality of life(Sartori et al., 2021). Skeletal muscle possesses remarkable plasticity, defined as adaptive changes in muscle mass, quality, or function in response to metabolic demand — a capacity that is compromised in individuals with obesity(Flück and Hoppeler, 2003). Obesity-induced muscle atrophy is accompanied by lipid accumulation, exacerbated inflammation, impaired insulin sensitivity, mitochondrial dysfunction, oxidative stress, and shifts in muscle fiber composition in muscle, manifested as reduced oxidative fibers and elevated glycolytic fiber proportions(Castillo et al., 2025; Jun et al., 2023). Approximately 18% of type 2 diabetes (T2D) patients develop skeletal muscle atrophy(Ai et al., 2021). Exercise training is currently the most effective clinical intervention for improving skeletal muscle function and counteracting obesity-induced muscle dysfunction and wasting(Smith et al., 2023). To date, there remain no FDA-approved drugs specifically targeting skeletal muscle atrophy.

Peroxisome proliferator-activated receptor γ coactivator 1α (PGC-1α), a core transcriptional coactivator governing skeletal muscle mitochondrial function and oxidative metabolism, is canonically activated by the p38 mitogen-activated protein kinase (p38 MAPK) cascade to orchestrate mitochondrial adaptation to contractile and metabolic stress(Cao et al., 2025). While PGC-1α directs oxidative remodeling, skeletal muscle mass is governed by established pathways such as insulin/IGF1–AKT–mTOR and TGFβ/myostatin/activin signaling. The insulin/IGF1–IGF1R–mTOR axis maintains muscle mass by promoting protein synthesis: IGF1 ligation to IGF1R initiates a phosphorylation cascade that activates mTORC1. Activated mTORC1 subsequently phosphorylates ribosomal protein S6 kinase (S6K1) and ribosomal protein S6 (S6), thereby enhancing myofibrillar protein synthesis(Sartori et al., 2021). Intriguingly, individuals with obesity show approximately 25% lower IGF1R protein abundance in skeletal muscle than their non-obese counterparts, concomitant with blunted protein synthesis and the emergence of muscle atrophy(Freitas et al., 2023). Even so, the mechanisms underlying obesity-mediated downregulation of muscular IGF1R remain incompletely defined.

As a member of the Eph receptor family, EphB4 is expressed in the liver, skeletal muscle, and brown adipose tissue. Our prior work demonstrated that hepatic EphB4 interacts with insulin receptor (InsR)(Liu et al., 2022). InsR and IGF1R share substantial structural homology and are functionally required for the maintenance of skeletal muscle mass and metabolic homeostasis(O’Neill et al., 2016). Notably, their ligands exhibit cross-reactivity toward both receptors, a feature that reinforces their functional overlap. Genetic studies demonstrate that skeletal muscle-specific deletion of InsR and IGF1R triggers muscle atrophy and compromises muscle function. These observations collectively raise the hypothesis that EphB4 may regulate skeletal muscle atrophy via the IGF1R signaling axis.

Here, we show that obesity augments the interaction between EphB4 and IGF1R in skeletal muscle. This interaction drives IGF1R degradation, which in turn suppresses p38–PGC-1α and mTOR signaling. Such signaling suppression leads to reduced muscle mass and impaired muscle function. Together, these results identify skeletal muscle EphB4 as a potential therapeutic target for obesity-associated muscle atrophy.

## RESULTS

### Skeletal muscle EphB4 is upregulated in obesity and physical inactivity and suppressed by exercise

To gain insight into the relevance of skeletal muscle EphB4 in obesity, we investigated EphB4 expression in skeletal muscle under obese conditions and its responsiveness to exercise in both human and mouse samples. Analysis of a public GEO dataset (GSE231509) revealed that *EphB4* mRNA abundance in the vastus lateralis was significantly higher in individuals with obesity compared to non-obese controls (**Figure 1A**). High-fat diet (HFD)-induced obesity mice led to muscle atrophy and showed an impaired phenotype of muscle function and running capacity(Lee et al., 2015). Consistent with the human transcriptomic data, both EphB4 mRNA and protein levels were elevated in the tibialis anterior (TA) muscle of mice fed an HFD for 24 weeks compared with normal chow (NC)-fed littermates (**Figure 1B-C**). Leptin receptor-deficient diabetic (*db/db*) mice, an established genetic mouse model of type 2 diabetes, displayed a marked reduction in muscle mass (**Figure S1A**). Concordantly, EphB4 mRNA expression was also increased in the TA and extensor digitorum longus (EDL) muscles of *db/db* mice (**Figure S1B**). Furthermore, GEO dataset (GSE242202) showed that skeletal muscle EphB4 mRNA was significantly higher in physically inactive young patients with knee or hip osteoarthritis relative to age-matched healthy active controls (**Figure 1D**). In contrast, 3–4 weeks of treadmill exercise training markedly reduced both EphB4 mRNA and protein abundance in the TA muscle of NC-fed and HFD-fed mice (**Figure 1E-I**).

**Figure 1.**
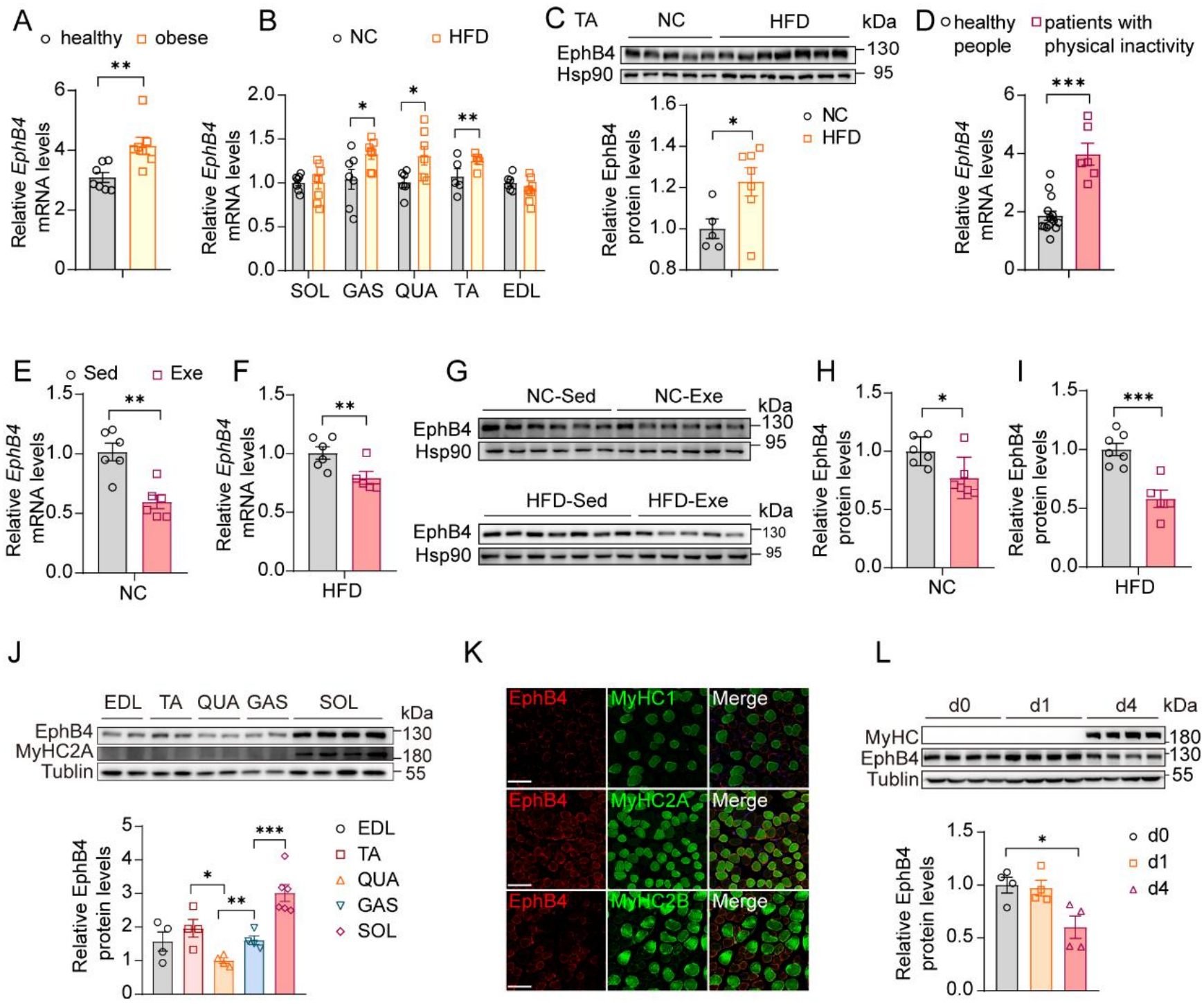
EphB4 expression was upregulated in obesity. **A.** Relative EphB4 mRNA levels in vastus lateralis muscle of human subjects with obesity (GSE231509) (n=7). **B.** Relative EphB4 mRNA expression in SOL, GAS, QUA, TA and EDL muscles from NC and HFD-fed male mice after 24 weeks of feeding (n=5–8). **C.** EphB4 protein abundance in TA muscle of NC and HFD-fed male mice at 24 weeks (n=5–6). **D.** Relative EphB4 mRNA levels in vastus lateralis muscle from young knee or hip osteoarthritis patients (GSE242202) (n=6–15). **E–F.** TA EphB4 mRNA expression after 4-week treadmill training in male mice fed NC for 24 weeks (**E**) and after 3-week treadmill training in male mice fed HFD for 32 weeks (**F**) (n=5–6). **G–I.** Western blots and quantification of EphB4 protein in TA muscle after 4-week treadmill training in male mice fed NC for 24 weeks (**G, H**) or 3-week treadmill training in male mice fed HFD for 32 weeks (**G, I**) (n=5–6). **J.** Western blot quantification of EphB4 protein in EDL, TA, QUA, GAS and SOL muscles from 6-week-old male mice (n=4–6). **K.** Confocal immunofluorescence of EphB4 (red) and fiber-type-specific MyHC isoforms (green) in 8-week-old male mouse skeletal muscle. Scale bar, 100 μm. **L.** EphB4 protein levels in C2C12 myoblasts before differentiation and at 1 and 4 days post-differentiation (n=4). Data are mean ± SEM. Student’s two-tailed t-test, *p < 0.05, **p < 0.01, ***p < 0.001. EDL, extensor digitorum longus; TA, tibialis anterior; QUA, quadriceps; GAS, gastrocnemius; SOL, soleus; MyHC, myosin heavy chain.

We next characterized the distribution of EphB4 across distinct skeletal muscle subtypes by measuring its mRNA and protein levels in the EDL, TA, quadriceps (QUA), gastrocnemius (GAS), and soleus (SOL) muscles of C57BL6/J mice. EphB4 protein expression was highest in the soleus, an oxidative fiber-enriched muscle, followed by the TA (**Figure 1J**). *EphB4* mRNA abundance peaked in the TA (**Figure S1C**). Skeletal muscle is composed of four major fiber types defined by myosin heavy chain (MyHC) isoform expression and contractile metabolism: slow-twitch oxidative MyHC1, fast-twitch oxidative-glycolytic MyHC2A, fast-twitch intermediate-glycolytic MyHC2X, and fast-twitch glycolytic MyHC2B(Schiaffino and Reggiani, 2011). The TA contains a mixed population of oxidative and glycolytic fibers, predominantly MyHC2A (IIA) and MyHC2B (IIB) isoforms(Schiaffino and Reggiani, 2011). Immunofluorescent staining revealed robust colocalization of EphB4 with MyHC2A-positive fibers, limited overlap with MyHC1-positive fibers, and minimal colocalization with MyHC2B-positive fibers (**Figure 1K**). These findings indicate that EphB4 exhibits preferential expression within fast-twitch oxidative-glycolytic MyHC2A fibers. Interestingly, EphB4 protein abundance declined progressively during C2C12 myotube maturation, coinciding with the upregulation of myosin heavy chain proteins (**Figure 1L**).

Collectively, these data demonstrate that skeletal muscle EphB4 expression is upregulated under conditions of obesity and physical inactivity, while exercise training suppresses its expression. Furthermore, EphB4 displays preferential localization to MyHC2A-positive muscle fibers.

### Skeletal muscle-specific deletion of *EphB4* increased muscle mass

To define the in vivo function of EphB4, we generated skeletal muscle-specific EphB4 deletion using the Cre–loxP system. Mice harboring the floxed EphB4 allele (*EphB4* fl/fl) were crossed with transgenic mice expressing Cre recombinase under the control of the myosin light chain 1f (*Mlc1f*) promoter(Bothe et al., 2000), yielding skeletal muscle-specific *EphB4* knockout (*EphB4* MKO) mice (**Figure S2A**). Quantitative PCR (qPCR) and immunoblotting confirmed that EphB4 expression was depleted by more than 50% in the skeletal muscle of EphB4 MKO mice (**Figure S2B-C**), whereas EphB4 mRNA abundance remained unaltered in the liver, epididymal white adipose tissue (eWAT), and heart (**Figure S2D**).

We next quantified skeletal muscle weights in NC-fed and HFD-fed *EphB4* fl/fl and *EphB4* MKO mice, both at baseline and following treadmill exercise training (**Figure 2A**) to dissect the independent and combined effects of HFD challenge and exercise. Representative images of dissected muscles from HFD-fed animals are shown in **Figure 2B**. Consistent with prior reports of HFD-induced muscle atrophy(Lee et al., 2015), the muscle-to-body weight ratio was reduced in HFD-fed mice relative to NC-fed controls (**Figure 2A**, **Figure S2E-F**). After four weeks of treadmill training, *EphB4* MKO mice exhibited a significantly higher TA muscle-to-body weight ratio compared with *EphB4* fl/fl littermates in both NC and HFD groups (**Figure 2A**), indicative of greater muscle mass. Elevated SOL and EDL muscle-to-body weight ratios were also observed in *EphB4* MKO mice versus *EphB4* fl/fl controls under both dietary conditions (**Figure S2E-2F**). To complement these loss-of-function studies, we established a skeletal muscle-specific EPHB4 overexpression model via intramuscular delivery of myoAAV with an MHCK7 promoter(Tabebordbar et al., 2021). Western blot analysis verified robust EPHB4 protein overexpression in the TA muscle (**Figure S2G-H**), and this manipulation led to a reduction in relative TA muscle weight (**Figure 2C**). Profiling of myogenic gene expression revealed significant upregulation of *Mb*, *MyoD1*, and *Mef2d* in the TA muscle of both NC- and HFD-fed EphB4 MKO mice (**Figure 2D-E**). Given that MyHC constitutes the most abundant muscle protein(Lefaucheur, 2010), we further assessed MyHC isoform expression: protein levels of MyHC2A and MyHC2B were increased in the TA muscle of *EphB4* MKO mice (**Figure 2F-G**). In vitro, *EphB4* deletion elevated total MyHC protein abundance in differentiated C2C12 myotubes but not in undifferentiated myoblasts (**Figure S2I-J**). Isoform-specific analysis showed increased protein levels of MyHC1, MyHC2A, and MyHC2X in *EphB4-*knockout (*EphB4* KO) C2C12 myotubes (**Figure S2K–L**). Reciprocally, adenovirus-mediated EPHB4 overexpression (EPHB4 OE) in C2C12 myotubes suppressed total MyHC and individual MyHC isoform protein expression (**Figure S2M–O**).

**Figure 2.**
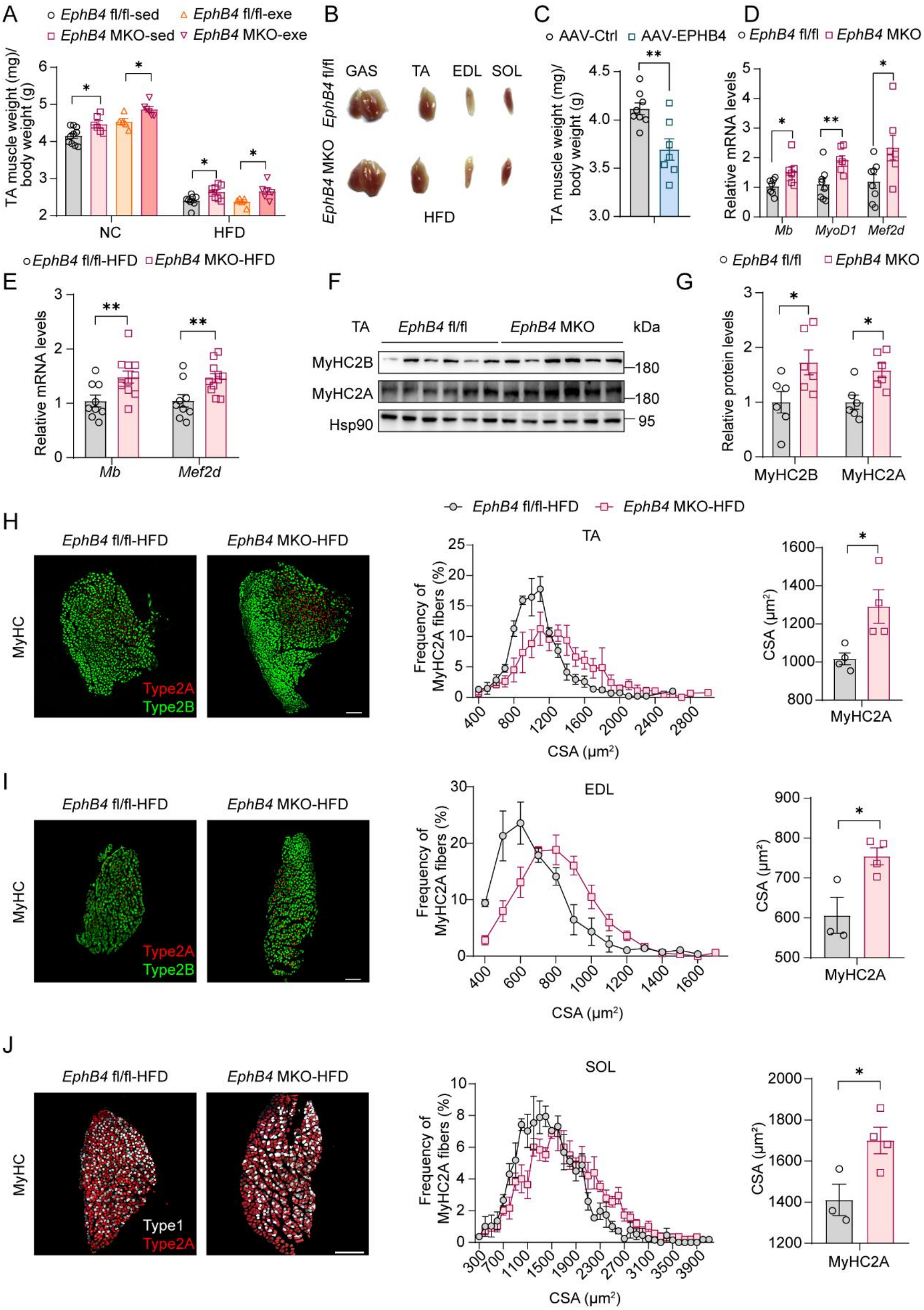
*EphB4* MKO increased muscle mass and promoted muscle hypertrophy. **A.** Muscle weight-to-body weight ratios in 24-week-old *EphB4* fl/fl and *EphB4* MKO male mice under sedentary conditions or following 4 weeks of treadmill exercise; mice were fed normal chow (NC) or a high-fat diet (HFD) for 32 weeks (n=6–10). **B.** Representative photographs of dissected skeletal muscles from *EphB4* fl/fl and *EphB4* MKO male mice fed HFD for 24 weeks. **C.** TA muscle weight (mg) normalized to body weight (g) in 24-week-old NC male mice receiving AAV-Ctrl or AAV-EPHB4 (n=7–8). **D–E.** qPCR analysis of myogenic gene expression in TA muscle from 16-week-old *EphB4* fl/fl and *EphB4* MKO male mice fed NC (**D**) or HFD for 24 weeks (**E**) (n=5–8). **F–G.** Representative western blots (**F**) and quantitative analysis (**G**) of MyHC2B and MyHC2A protein abundance in TA muscle from 16-week-old NC *EphB4* fl/fl and *EphB4* MKO male mice (n=6). **H–J.** Representative immunofluorescence staining for myosin heavy chain isoforms (MyHC2A–red, MyHC2B–green, MyHC1–white) in TA (**H**), EDL (**I**), and SOL (**J**) muscles from *EphB4* fl/fl and *EphB4* MKO male mice fed HFD for 24 weeks. The cross-sectional area of type 2A myofibers was quantified using ImageJ, as shown in the right panels (n=3–4). Scale bar, 500 μm. Data are expressed as mean ± SEM. Statistical significance was evaluated using Student’s two-tailed t-test. *p<0.05, **p<0.01, ***p<0.001.

Myofiber cross-sectional area (CSA) serves as a critical marker of myofiber hypertrophy, which is a major determinant of skeletal muscle mass. Immunofluorescence analysis demonstrated that the average CSA of MyHC2A-positive fibers in the TA, EDL, and SOL muscles were substantially larger in *EphB4* MKO mice than in *EphB4* fl/fl controls (**Figure 2H-J**). This finding aligns with our earlier observation of increased muscle mass in *EphB4* MKO mice and the preferential localization of EphB4 to MyHC2A-positive fibers. Notably, EphB4 deletion did not alter the CSA of MyHC1-positive fibers in the soleus (**Figure S2P-Q**). Collectively, these data show that skeletal muscle-specific EphB4 ablation promotes muscle hypertrophy and upregulates myosin heavy chain expression.

### *EphB4* MKO mice exhibited enhanced running performance

Since muscle fiber-type composition is a critical determinant of oxidative metabolism and endurance capacity, we next examined fiber-type gene expression in skeletal muscle. In HFD-fed mice, exercise markedly upregulated genes linked to oxidative fibers and repressed glycolytic fiber-associated transcripts relative to sedentary littermates (**Figure 3A**). This observation aligns with established evidence that exercise remodels muscle fiber composition toward an oxidative phenotype(Plotkin et al., 2021). Importantly, EphB4 ablation further augmented this oxidative fiber shift in exercised mice. Remarkably, sedentary HFD-fed *EphB4* MKO mice recapitulated the fiber-type gene expression signature of exercised HFD-fed controls (**Figure 3A**), indicating that EphB4 deletion recapitulates key transcriptional features of the exercise-adapted muscle phenotype. To independently verify these transcriptomic results, we performed succinate dehydrogenase (SDH) histochemical staining on TA muscle cross-sections. SDH staining was consistent with the qPCR data: EphB4 MKO mice displayed a substantially higher fraction of SDH-positive oxidative fibers than *EphB4* fl/fl controls under both NC and HFD dietary conditions (**Figure 3B-C**), supporting a role for EphB4 loss in expanding the oxidative fiber pool in skeletal muscle.

**Figure 3.**
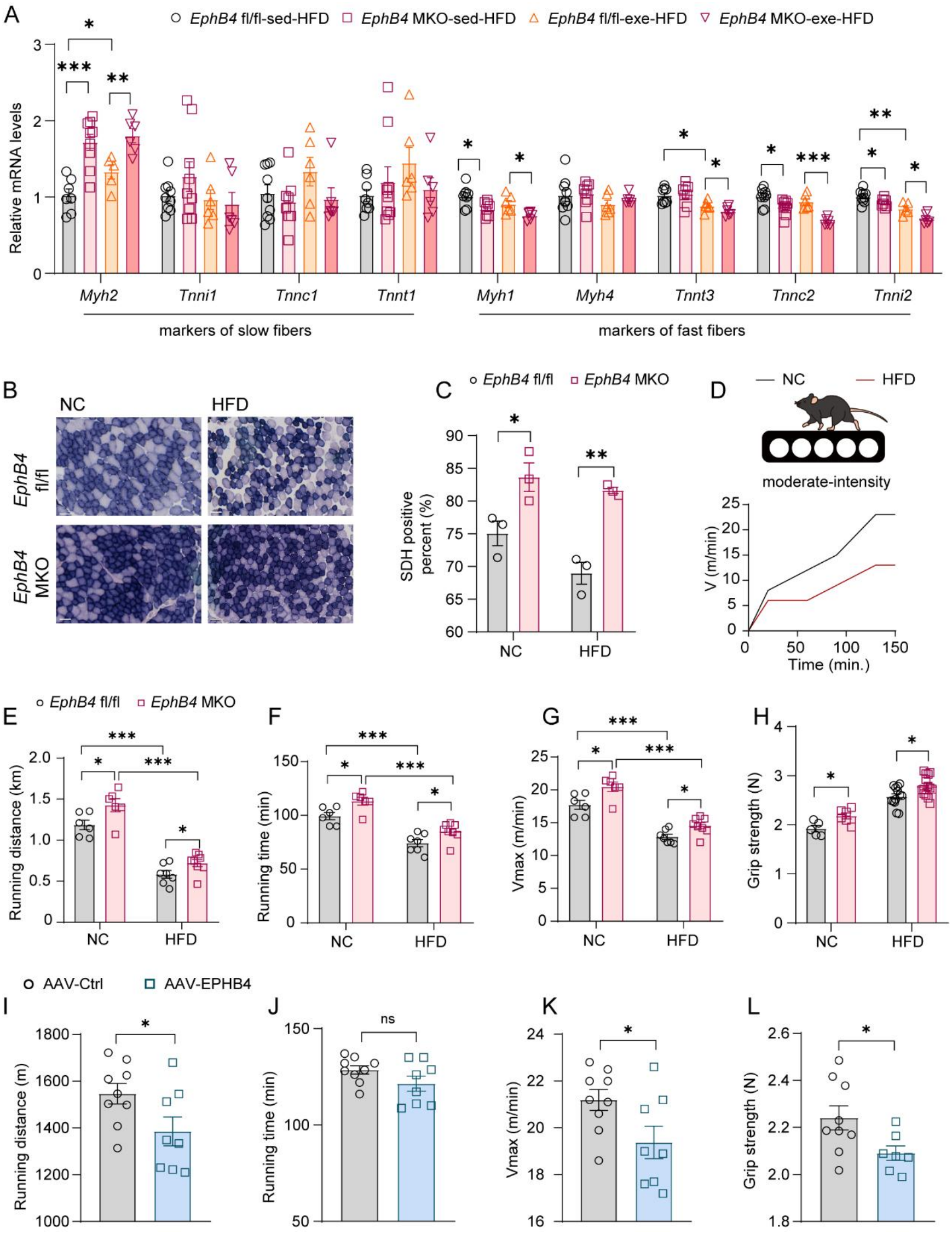
*EphB4* MKO enhanced mice muscle oxidative fiber proportion and moderate-intensity running capacity. **A.** qPCR analysis of oxidative and glycolytic fiber markers in TA muscle from HFD-fed for 32 weeks *EphB4* fl/fl and *EphB4* MKO male mice in sedentary or 4-week treadmill exercise training conditions (n=6). **B-C**. Representative succinate dehydrogenase (SDH)-staining images (**B**) and quantification (**C**) of SDH-positive fibers proportion (n=3) of TA muscle from 16-week-old NC male and HFD-fed for 24 weeks *EphB4* fl/fl and *EphB4* MKO male mice. Scale bar, 100 μm. **D.** Protocol for moderate-intensity running capacity test for HFD and NC mice. **E-G.** moderate-intensity treadmill endurance running performance. Running distance (**E**), running time (**F**) and the maximum of velocity (**G**) in 20-week-old NC and HFD-fed for 24 weeks *EphB4* fl/fl and *EphB4* MKO male mice (n=6-8). **H**. Grip strength in 20-week-old NC and HFD-fed for 16 weeks *EphB4* fl/fl and *EphB4* MKO male mice (n=10). **I-K**. Moderate-intensity treadmill endurance running performance. Running distance (**I**), running time (**J**) and the maximum of velocity (**K**) in 20-week-old NC AAV-Ctrl and AAV-EPHB4 male mice (n=7-9). **L**. Grip strength in 20-week-old NC AAV-Ctrl and AAV-EPHB4 mice (n=7-9). Data are expressed as mean ± SEM. Statistical significance was evaluated using Student’s two-tailed t-test. *p<0.05, **p<0.01, ***p<0.001.

Oxidative fibers confer superior fatigue resistance relative to glycolytic fibers and are the primary fiber subtype engaged during low-to-moderate intensity exercise(Plotkin et al., 2021). Given the increased abundance of oxidative fibers in *EphB4* MKO mice, we next assessed their moderate-intensity treadmill running capacity (**Figure 3D**). HFD-induced obesity profoundly compromised treadmill endurance compared with NC-fed controls (**Figure 3E-G**). Strikingly, EphB4 MKO mice attained greater running distances, longer exercise durations, and higher maximal running speeds than their littermate controls, irrespective of diet (NC or HFD) (**Figure 3E-G**). *EphB4* MKO mice also exhibited higher grip strength than *EphB4* fl/fl controls in both NC and HFD groups (**Figure 3H**). Conversely, mice with myoAAV-mediated skeletal muscle EPHB4 overexpression (AAV-EPHB4) displayed impaired moderate-intensity exercise capacity and reduced grip strength relative to vector controls (**Figure 3I-L**).

Collectively, these data demonstrate that skeletal muscle-specific EphB4 ablation improves exercise performance, whereas muscle EPHB4 overexpression produces the opposite functional outcome.

### Skeletal muscle *EphB4* deficiency enhanced mitochondria oxidative phosphorylation

Mitochondria are central organelles supporting skeletal muscle energy metabolism. Prior work has shown that skeletal muscle mitochondria from HFD-induced obese mice are smaller and more fragmented relative to those from lean littermates, a morphological change linked to compromised mitochondrial function(Jheng et al., 2012; Tábara et al., 2025). To evaluate whether EphB4 deletion alters mitochondrial ultrastructure, we performed transmission electron microscopy (TEM) on TA muscle from *EphB4* fl/fl control and *EphB4* MKO mice after 24 weeks of HFD feeding (**Figure 4A**). Quantitative analysis of TEM images revealed that EphB4 MKO mice exhibited a significantly larger mean mitochondrial area, alongside a reduced lipid droplet fractional area compared with controls (**Figure 4B–C**). Mitochondrial dynamics, defined as the balance of fission and fusion, regulate mitochondrial morphology, quality and quantity(Tábara et al., 2025). qPCR analysis of TA muscle from HFD-fed animals demonstrated that transcript levels of fusion-related genes (*Mfn1*, *Mfn2*, *Opa1*) were significantly upregulated in *EphB4* MKO mice, whereas expression of the fission gene *Fis1* remained unchanged between genotypes (**Figure 4D**). We next assessed the abundance of mitochondrial OXPHOS subunits. Immunoblotting showed elevated OXPHOS subunit protein levels in HFD-fed *EphB4* MKO mice (**Figure 4E–F**) and *EphB4* KO C2C12 myotubes (**Figure S3A–B**); conversely, OXPHOS subunits were reduced in EPHB4 OE C2C12 myotubes (**Figure 4G–H**). In line with these protein data, mRNA transcripts encoding oxidative phosphorylation components, including *Cycs*, *Cpt1b*, and *Sdhb*, were markedly increased in HFD-fed *EphB4* MKO mice (**Figure 4I**). Consistent with improved mitochondrial oxidative function, quadriceps triglyceride content and circulating lactate concentrations were lower in EphB4 MKO mice (**Figure S3C–D**). Notably, mitochondrial DNA (mtDNA) copy number did not differ between *EphB4* MKO and *EphB4* fl/fl mice (**Figure S3E**).

**Figure 4.**
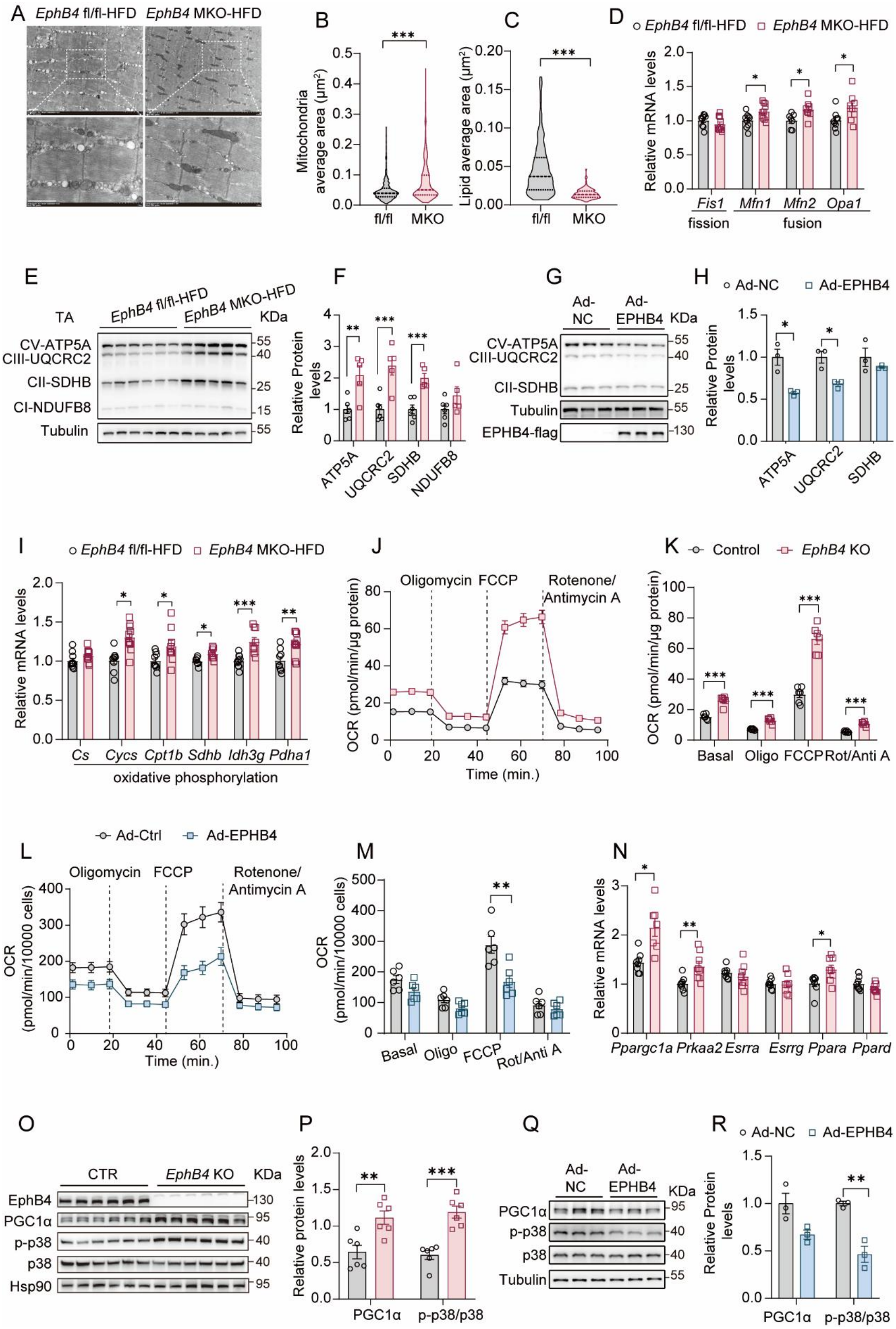
*EphB4* MKO enhanced mice muscle mitochondria oxidative phosphorylation. **A.** Representative transmission electron micrographs of TA muscle from HFD-fed for 24 weeks *EphB4* fl/fl and *EphB4* MKO male mice. Scale bar, 1 μm. **B-C.** Quantification of mitochondria (**B**) and lipid (**C**) area were calculated from images in (**A**) using ImageJ software. **D**. qPCR analysis of genes related to mitochondria fission and fusion in TA muscle from HFD-fed for 24weeks *EphB4* fl/fl and *EphB4* MKO male mice (n=8). **E-F.** Western blot (**E**) and quantitative analysis (**F**) of mitochondrial oxidative phosphorylation (OXPHOS) complex subunits of TA muscle from HFD-fed for 24 weeks *EphB4* fl/fl and *EphB4* MKO male mice (n=5-6). **G-H.** Western blot (**G**) and quantitative analysis (**H**) of mitochondrial oxidative phosphorylation (OXPHOS) complex subunits from Ad-Ctrl and Ad-EPHB4 C2C12 myotubes (n=3). **I**. qPCR analysis of genes related to mitochondria oxidative phosphorylation in TA muscle from HFD-fed for 24weeks *EphB4* fl/fl and *EphB4* MKO male mice (n=8). **J** and **L.** Oxygen consumption rate (OCR) in C2C12 myotubes with *EphB4* KO (**J**) or *EPHB4* OE (**L**) (n=5). **K** and **M**. Baseline OCR and OCR of sequential supplementation with 1.5 μM oligomycin, 1.5 μM FCCP, and 1 μM rotenone/antimycin were determined in C2C12 myotubes differentiated for 4 days with *EphB4* KO (**K**) or *EPHB4* OE (**M**) (n=5). **N.** qPCR analysis of nuclear receptor genes related to muscle performance in TA muscle from 13-week-old NC *EphB4* fl/fl and *EphB4* MKO male mice (n=8). **O-P.** PGC1α and p-p38/p38 protein level (**O**) and quantitative analysis (**P**) of C2C12 *EphB4* KO myotubes (n=6). **Q-R.** Western blot (**Q**) and quantitative analysis (**R**) of EphB4 protein level in AD-Ctrl and AD-EPHB4 C2C12 myotubes (n=3). Data are expressed as mean ± SEM. Statistical significance was evaluated using Student’s two-tailed t-test. *p<0.05, **p<0.01, ***p<0.001.

To directly interrogate mitochondrial respiratory function, we measured oxidative capacity using Seahorse extracellular flux assays. Oxygen consumption rate (OCR) recordings revealed substantially enhanced mitochondrial respiration in two independent *EphB4*-KO C2C12 myotube clones (F**igure 4J–K****, Figure S3F–G**), consistent with the upregulation of oxidative phosphorylation-associated transcripts observed in these cells (**Figure S3H**). By contrast, EPHB4 OE C2C12 myotubes displayed the reciprocal phenotype, with reduced OCR and downregulated OXPHOS-related gene expression (**Figure 4L–M, Figure S3I**). Further qPCR profiling showed that mRNA levels of nuclear receptors and transcriptional coactivators controlling skeletal muscle energy metabolism and remodeling were higher in *EphB4* MKO mice than in *EphB4* fl/fl controls under both NC and HFD dietary conditions (**Figure 4N, Figure S3J**). The p38 MAPK-PGC1α axis serves as a core signaling module governing skeletal muscle mitochondrial biogenesis and oxidative remodeling(Akimoto et al., 2005). In agreement with this, the ratios of phosphorylated p38 to total p38 and total PGC-1α protein abundance were increased in *EphB4*-KO C2C12 myotubes (**Figure 4O–P**) and decreased in EPHB4 OE myotubes (**Figure 4Q–R**). Angiogenesis is associated with the supply of oxygen and nutrients to muscle tissue, and it is an important factor for muscle performance(Ross et al., 2023). Nevertheless, transcript levels of angiogenesis-associated genes were unaltered in *EphB4* MKO muscle (**Figure S3K**). Mitophagy, a key process involved in maintaining mitochondria activity(Ma et al., 2020), also showed no difference between the two groups, as reflected by comparable mRNA levels of mitophagy-related genes (**Figure S3L**).

Taken together, these findings indicate that the greater fraction of oxidative fibers and improved running endurance seen in *EphB4* MKO mice were coupled to enhanced mitochondrial oxidative respiratory capacity.

### Skeletal muscle-specific knockout of *EphB4* improved insulin sensitivity and muscle glycogen levels

Skeletal muscle is one of the three primary target tissues for insulin and plays a pivotal role in maintaining whole-body glucose homeostasis. Notably, skeletal muscle acts as a major organ mediating insulin’s hypoglycemic effects in the postprandial period: it facilitates glucose uptake into muscle cells and promotes the storage of glucose as muscle glycogen, thereby making a significant contribution to reducing plasma glucose levels(Sylow et al., 2021). Given our prior findings that *EphB4* MKO mice increased the proportion of oxidative muscle fibers, a phenotype associated with enhanced insulin sensitivity(Albers et al., 2014), we sought to test whether *EphB4* ablation could rescue insulin resistance in HFD-induced obese mice. *EphB4* deletion did not alter body weight under either NC or HFD feeding conditions (**Figure 5A**) The insulin tolerance tests (ITT) and glucose tolerance tests (GTT) showed that *EphB4* MKO ameliorated systemic insulin resistance and improved glucose tolerance in HFD-fed mice (**Figure 5B–E**), while it produced no detectable metabolic changes in NC-fed animals (**Figure S4A–B**). Compared with the control mice, HFD-fed *EphB4* MKO mice exhibited markedly reduced circulating insulin levels both baseline and 10 minutes after intragastric glucose administration (**Figure 5F**), indicating that *EphB4* ablation ameliorated HFD-induced hyperinsulinemia. Additionally, HFD-fed *EphB4* MKO mice had significantly decreased circulating total cholesterol (TC) levels (**Figure 5G**), but plasma free fatty acid (FFA) levels were not changed (**Figure S4C**). Reduced liver TC and triglyceride (TG) levels were also observed in HFD-fed *EphB4* MKO mice (**Figure S4D-E**). No differences in plasma TC and insulin were observed between NC-fed *EphB4* MKO and *EphB4* fl/fl mice (**Figure S4F-G**). The enhanced insulin sensitivity was further provided by the increased phosphorylated AKT (pAKT)/AKT ratio in the TA muscle of HFD-fed *EphB4* MKO mice following intraperitoneal insulin injection (**Figure 5H-I**), but this effect was not observed in eWAT or liver (**Figure S4H-K**).

**Figure 5.**
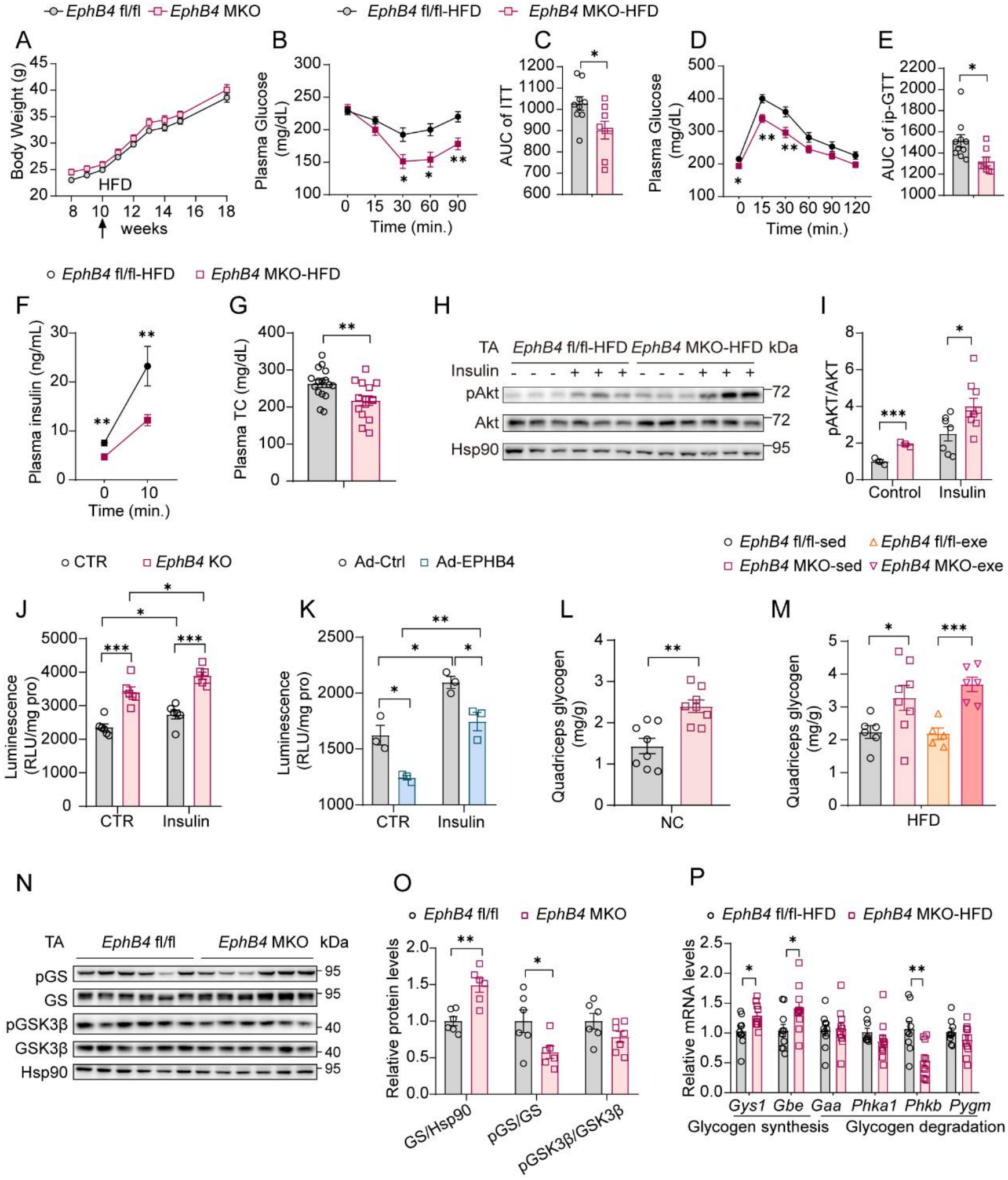
Loss of EphB4 in skeletal muscle improved insulin sensitivity in HFD-fed mice. **A.** Body weight of NC and HFD-fed *EphB4* fl/fl and *EphB4* MKO male mice. **B-C**. Insulin tolerance test (ITT) and the AUC of ITT in HFD *EphB4* fl/fl and *EphB4* MKO male mice (n=8). **D-E**. Glucose tolerance test (GTT) and the AUC of GTT in HFD *EphB4* fl/fl and *EphB4* MKO male mice (n=7). **F.** Plasma insulin level at 0 and 10 min after intraperitoneal injection of glucose in HFD-fed for 20 weeks *EphB4* fl/fl and *EphB4* MKO male mice after 6-hour fasting (n=9). **G**. Plasma total cholesterol level in HFD-fed for 24 weeks *EphB4* fl/fl and *EphB4* MKO male mice (n=15). **H-I.** pAKT/AKT protein level with or without intraperitoneal injection of insulin in TA muscle from HFD-fed for 24 weeks *EphB4* fl/fl and *EphB4* MKO male mice (n=8). **J**-**K**. Glucose uptake with or without 100 nM insulin stimulation for 1 hour in L6 *EphB4* KO (**J**) (n=6) or L6 *EPHB4* OE myotubes (**K**) (n=3). **L**. Quadriceps glycogen level from 16-week-old NC *EphB4* fl/fl and *EphB4* MKO male mice (n=7). **M**. Quadriceps glycogen level from HFD-fed for 32 weeks *EphB4* fl/fl and *EphB4* MKO male mice after sedentary or 4-week treadmill exercise training (n=5-8). **N**-**O**. Western blot (**N**) and quantitative analysis (**O**) of pGS/GS and pGSK3β/GSK3β protein level in TA muscle from 16-week-old NC *EphB4* fl/fl and *EphB4* MKO male mice (n=5-6). **P**. mRNA level of genes related glycogen synthesis and glycogen degradation in TA muscle from HFD-fed for 24 weeks *EphB4* fl/fl and *EphB4* MKO mice (n=9). ITT, insulin tolerance test; GTT, glucose tolerance test. Data are expressed as mean ± SEM. Statistical significance was evaluated using Student’s two-tailed t-test. *p<0.05, **p<0.01, ***p<0.001.

Skeletal muscle is responsible for approximately 80% of postprandial glucose uptake under insulin stimulation(Carnagarin et al., 2015). To further define the role of *EphB4* in glucose handling, we assessed the functional assays in *EphB4* KO and EPHB4 OE L6 myotubes. *EphB4* deletion augmented both basal and insulin-stimulated glucose uptake, whereas EPHB4 overexpression produced the opposite effect (**Figure 5J-K**). T2DM patients exhibit reduced skeletal muscle glycogen, with the deficit most pronounced in type IIa fibers(He and Kelley, 2004). We found that HFD feeding decreased the mRNA levels of muscle glycogen synthesis-related genes and increased those of glycogen degradation related genes (**Figure S4L-M**). NC-fed EphB4 MKO mice possessed significantly higher skeletal muscle glycogen content compared with controls (**Figure 5L**). In the HFD background, *EphB4* MKO mice also showed elevated muscle glycogen levels relative to *EphB4* fl/fl littermates, both before and after four weeks of treadmill exercise training (**Figure 5M**). Consistent with these findings, immunoblotting and qPCR assays revealed increased abundance of active glycogen synthase (GS) protein in the TA muscle of NC-fed EphB4 MKO mice (**Figure 5N–O**).

In HFD-fed mice, genes driving glycogen synthesis were markedly upregulated, while transcripts mediating glycogen breakdown were downregulated upon EphB4 ablation (**Figure 5P**). Measurements of oxygen consumption (VO₂) and carbon dioxide production (VCO₂), readouts of whole-body aerobic metabolism, revealed no significant differences between genotypes (**Figure S4N–O**).

Taken together, these results demonstrated that skeletal muscle-specific EphB4 ablation improved glucose tolerance and insulin sensitivity in HFD-fed mice, and it also promoted cellular glucose uptake and augmented glycogen storage in skeletal muscle.

### EphB4 interacted with IGF1R and promoted IGF1R degradation in skeletal muscle

IGF1 and its receptor IGF1R play a critical role in maintaining skeletal muscle mass. We next investigated whether EphB4-IGF1R interaction occured in myoblasts, using both endogenous and overexpression systems. Co-immunoprecipitation (co-IP) of endogenous proteins confirmed that EphB4 bound IGF1R in C2C12 myoblasts, human myoblasts, and human skeletal muscle tissue (**Figure 6A-C**). Reciprocal binding was also detected in C2C12 myoblasts in the overexpression setting (**Figure S5A**). Notably, combined stimulation with insulin and IGF1 strengthened this interaction (**Figure 6D–E, Figure S5B-C**). Immunofluorescent staining validated the colocalization of EphB4 and IGF1R (**Figure S5D**). To test for direct physical interaction, we performed proximity ligation assays (PLA) in C2C12 cells co-expressing Flag-tagged IGF1R (Flag-IGF1R) and HA-tagged EPHB4 (EPHB4-HA). PLA signals verified a direct in situ interaction between EphB4 and IGF1R (**Figure 6F**). Furthermore, biolayer interferometry (BLI) confirmed a high-affinity binding between recombinant IGF1R and EPHB4 proteins (**Figure 6G**). To map the domains responsible for this interaction, we generated a series of truncated Flag-IGF1R and EPHB4-HA constructs. Co-IP assays yielded two key observations: (1) IGF1R interacted with the tyrosine kinase domain of EphB4; and (2) EphB4 bound to the β-subunit of IGF1R (**Figure S5E–F**). These results indicated that the interaction between EphB4 and IGF1R occurs on the intracellular side. In addition, EphB4 disrupted IGF1R homodimerization (**Figure 6H**) as well as IGF1R–InsR heterodimerization (**Figure S5G–H**).

**Figure 6.**
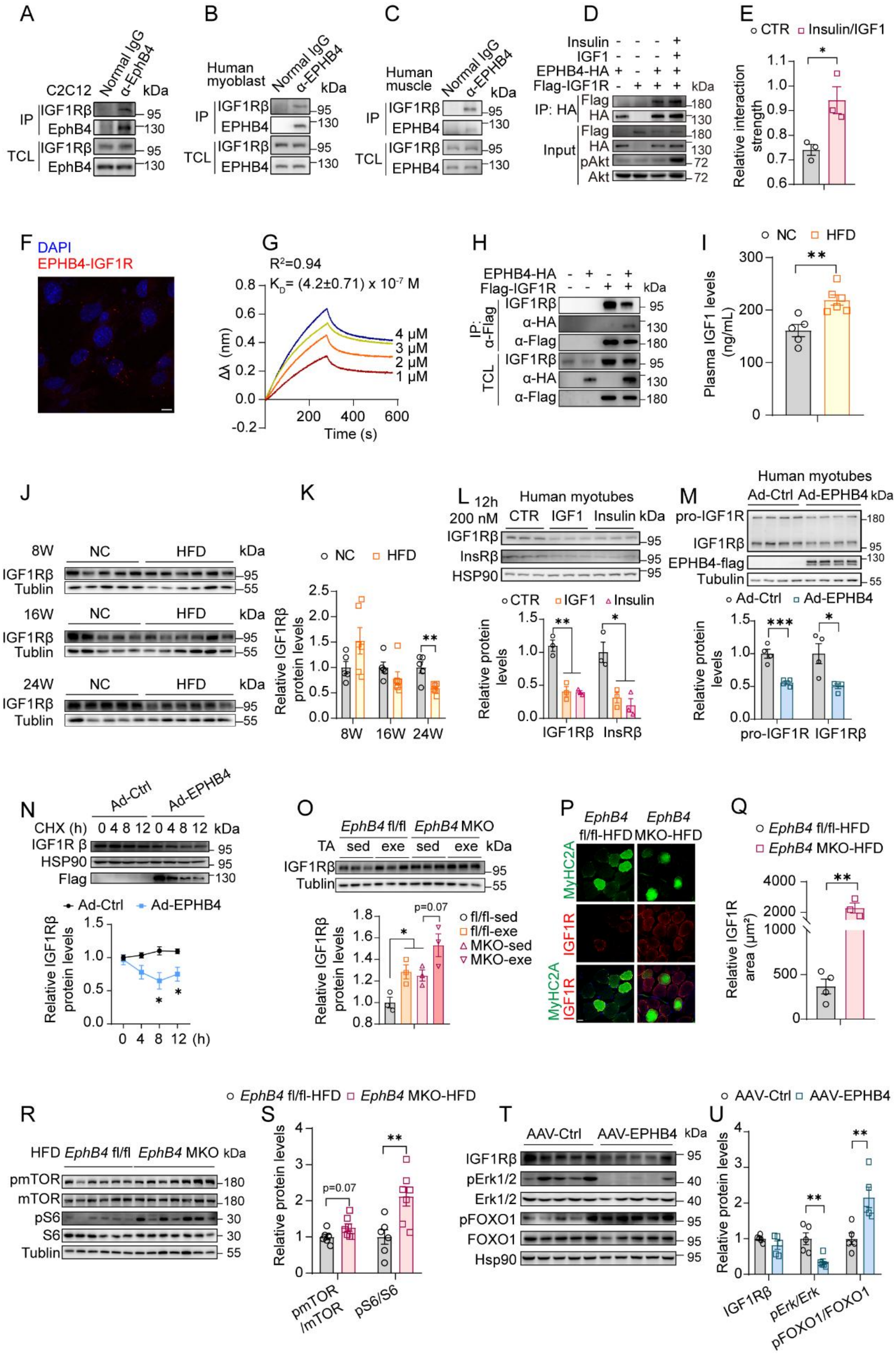
EphB4 had direct interaction with IGF1R in muscle. **A-C.** The interaction of endogenous EphB4 and IGF1R in C2C12 (**A**), human myoblasts (**B**) and human muscle (**C**). **D-E.** Co-IP experiment in C2C12 cells transfected EPHB4-HA and Flag-IGF1R with or without 100 nM IGF1 and 100 nM insulin co-stimulation for 30 minutes (**D**) and relative interaction strength was calculated (n=3) (**E**). **F.** PLA experiment detecting the direct interaction between EPHB4-HA and Flag-IGF1R in C2C12 cells. Scale bar, 10 μm. **G.** IGF1R and EphB4 protein binding affinity assay using BLI system. **H.** The endogenous IGF1Rβ level in C2C12 cells transfected EPHB4-HA and Flag-IGF1R. **I.** Plasma IGF1 levels in NC and HFD-24W male mice (n=5-6). **J-K.** IGF1Rβ protein level (**J**) and quantitative analysis (**K**) in TA muscle from HFD-fed for 8W, 16W, 24W male mice (n=5-6). **L.** IGF1Rβ and InsRβ protein level and quantitative analysis with 200 nM IGF1 or insulin treated for 12 hours in human myotubes (n=3). **M.** pro-IGF1R and IGF1Rβ protein level in Ad-Ctrl and Ad-EPHB4 human myotubes cells (n=4). **N.** IGF1Rβ protein level and quantitative analysis with 100 mg/mL CHX treated for 0, 4, 8, 12 hours from Ad-Ctrl and Ad-EPHB4 C2C12 myotubes (n=3). **O.** Western blot and quantitative analysis of IGF1Rβ protein level in TA muscle from 24-week-old NC *EphB4* fl/fl and *EphB4* MKO male mice in sedentary or 4-week treadmill exercise training conditions (n=3-4). **P-Q.** Immunostaining (**P**) and quantitative analysis (**Q**) of MyHC2A (green) and IGF1Rβ (red) in TA muscle from HFD-fed for 24 weeks EphB4 fl/fl and EphB4 MKO male mice (n=4). Scale bar, 20 μm. **R-S.** Western blot (**R**) and quantitative analysis (**S**) of downstream of IGF1-IGF1R signaling in HFD-fed for 24 weeks *EphB4* fl/fl and *EphB4* MKO male mice (n=6-7). **T-U.** Western blot (**T**) and quantitative analysis (**U**) of IGF1Rβ, and pErk1/2/Erk1/2 protein level of TA muscle in 24-week-old NC AAV-Ctrl and AAV-EPHB4 male mice (n=5). Data are expressed as mean ± SEM. Statistical significance was evaluated using Student’s two-tailed t-test. *p<0.05, **p<0.01, ***p<0.001.

Given that the EphB4–IGF1R interaction was enhanced upon co-stimulation with IGF1 and insulin, and HFD-induced obesity was known to elevate circulating insulin concentrations(Liu et al., 2022), we measured circulating insulin and IGF1. As expected, HFD feeding triggered both hyperinsulinemia (over 8-fold) (**Figure S5I**) and increased serum IGF1 levels (about 1.36-fold) (**Figure 6I**). Previous studies have reported reduced skeletal muscle IGF1R protein levels in obesity individuals(Freitas et al., 2023). Consistent with this, western blot analysis showed decreased skeletal muscle IGF1R protein levels in mice fed a HFD for 24 weeks (**Figure 6J-K**); a slight reduction in membrane-localized IGF1R protein was also observed in the skeletal muscle of HFD-fed mice (**Figure S5J**). To recapitulate the high circulating insulin and IGF1 concentrations seen in obese animals, we treated C2C12 myotubes with 200 nM insulin or IGF1 for 12 h. Mirroring the in vivo obese phenotype, high-dose insulin or IGF1 stimulation downregulated both IGF1R and InsR protein levels in human and C2C12 myotubes (**Figure 6L, Figure S5K**). Importantly, this ligand-driven reduction of IGF1R and InsR was rescued either by *EphB4* ablation in C2C12 myotubes or by pharmacological inhibition of EphB4 with NVP-BHG712 (NVP) (**Figure S5L–N, Figure S5O**). These results indicated that EphB4 facilitated the downregulation of IGF1R and InsR.

EPHB4 overexpression combined with cycloheximide (CHX) chase assays further confirmed that EPHB4 accelerated IGF1R protein turnover (**Figure 6M–N**). Our data presented earlier demonstrate that the EphB4 – IGF1R interaction occurs in EphB4 kinase domain within the intracellular region (**Figure S5E**); this region contains two motifs that bind to adaptor-related protein complex 2 (Ap2), ^623^YVKI^626^ and ^830^YWDM^833^ (Liu et al., 2022). Whereas AP-2 is the principal adaptor complex for clathrin-mediated endocytosis (CME) at the plasma membrane. We performed two rounds of co-immunoprecipitation experiments and found that EPHB4 formed a complex with the Ap2 subunit mu1 (AP2M1) and IGF1R in C2C12 cells (**Figure S5P**). Immunofluorescence revealed colocalization of IGF1R – EPHB4 with clathrin light chain (Clta). Furthermore, EPHB4-IGF1R also colocalized with late endosome marker RAB7 (**Figure S5Q–R**). Thus, the above results demonstrate that EphB4 promoted the clathrin-dependent endocytosis of IGF1R, followed by its entry into the lysosomal degradation pathway. By contrast, ubiquitination assays and MG132 inhibition experiments ruled out proteasome-dependent degradation of IGF1R downstream of EphB4 (**Figure S5S–T**).

Collectively, these experiments indicated that EphB4 directly interacted with IGF1R and promoted IGF1R degradation via the lysosomal pathway.

### *EphB4* MKO mice increased muscle IGF1R levels and its downstream signaling

Prolonged HFD feeding leads to significant reduction in skeletal muscle mass, accompanied by diminished activity of the IGF1-mTOR signaling pathway, while activating FoxO pathway that promote proteolysis(Castillo et al., 2025). To test whether the gain in muscle mass observed in *EphB4* MKO mice depended on the IGF1R pathway, we measured IGF1R expression in TA muscle from *EphB4* fl/fl and *EphB4* MKO mice under sedentary and treadmill-trained conditions. Immunoblotting and qPCR analyses of TA lysates showed that exercise increased both IGF1R protein and transcript abundance. Furthermore, *EphB4* ablation alone also elevated IGF1R protein and mRNA levels (**Figure 6O, Figure S6A**). These observations suggested that *EphB4* deletion recapitulated an exercise-like effect by upregulating IGF1R. Following exercise training, IGF1R protein and mRNA expression were further augmented in exercised *EphB4* MKO mice relative to sedentary *EphB4* MKO littermates (**Figure 6O, Figure S6A**). Immunofluorescence imaging confirmed that *EphB4* MKO expanded the IGF1R-positive signal area in skeletal muscle from HFD-fed animals (**Figure 6P–Q**). Additional signaling analyses showed that exercise increased phosphorylation of S6, a canonical marker of anabolic protein synthesis, and decreased phosphorylation of AMPK, a sensor of cellular energy stress. Notably, exercised *EphB4* MKO (*EphB4* MKO-exe) mice exhibited a higher pS6/S6 ratio and a lower pAMPK/AMPK ratio than controls (**Figure S6B–C**). In line with our earlier data, *EphB4* MKO upregulated MyHC2A and MyHC2B protein expression (**Figure S6B–C**). Circulating IGF1 concentrations were higher in NC-fed *EphB4* MKO-exe mice (**Figure S6D**). Critically, acute intraperitoneal IGF1 challenge demonstrated that skeletal muscle from EphB4 MKO mice possessed heightened sensitivity to IGF1 stimulation (**Figure S6E–F**).

A core anabolic function of IGF1 in skeletal muscle is to stimulate protein synthesis via S6K–S6 activation and suppress proteolysis by restraining FoxO1-dependent ubiquitin-mediated protein degradation(Sartori et al., 2021). Consistently, HFD-fed *EphB4* MKO mice displayed higher mTOR phosphorylation and pS6 abundance in TA muscle compared with *EphB4* fl/fl controls (**Figure 6R–S**). Indicators of protein breakdown were also suppressed in HFD-fed *EphB4* MKO mice, as reflected by altered FoxO1 phosphorylation and reduced total protein ubiquitination (**Figure S6G–H**). To directly quantify de novo protein synthesis, we performed the surface sensing of translation (SUnSET) assay(Goodman et al., 2011). Results showed that C2C12 *EphB4* KO myotubes exhibited increased protein synthesis (**Figure S6I-J**). In contrast, mice with AAV-mediated EPHB4 overexpression showed significantly decreased phosphorylation levels of ERK and increased phosphorylation levels of FOXO1 (**Figure 6T-U**). Correspondingly, C2C12 EPHB4 OE myotubes displayed reduced protein synthesis rate (**Figure S6K-L**).

Taken together, these results demonstrated that *EphB4* deficiency increased skeletal muscle mass by elevating muscle IGF1R abundance, boosting protein synthesis, and restraining protein degradation.

### Pharmacological inhibition of EphB4 improved muscle function and alleviated semaglutide-induced muscle wasting

To further explore the translational potential of targeting EphB4, we administered the EphB4 inhibitor NVP to *db/db* mice with concurrent exercise training; separately, NVP was also given to NC-fed lean mice (**Figure 7A, Figure S7L**). Body weight measured before and after NVP treatment was comparable between vehicle-treated and NVP-treated *db/db* or NC mice (**Figure S7A, Figure S7M**). At baseline, *db/db* mice in the two groups exhibited no significant differences in random blood glucose or exercise performance, including maximal running distance, duration and speed (**Figure S7B–S7E**). After 8 weeks of NVP treatment in *db/db* mice, together with 4 weeks of simultaneous exercise training, we evaluated skeletal muscle weight. Relative weights of the TA and GAS muscles were markedly higher in the NVP-treated *db/db* group than in vehicle controls (**Figure 7B**). We next assessed myofiber CSA, a key readout of skeletal muscle mass. The mean CSA of MyHC2A-positive myofibers was significantly larger in NVP-treated animals (**Figure 7C–D**). Functional exercise assays showed that NVP treatment increased maximal running distance, exercise duration and peak running speed in both *db/db* and NC mice (**Figure 7E–G**). Grip-strength tests further demonstrated that NVP administration augmented normalized grip strength in NC and *db/db* mice alike (**Figure 7H**).

**Figure 7.**
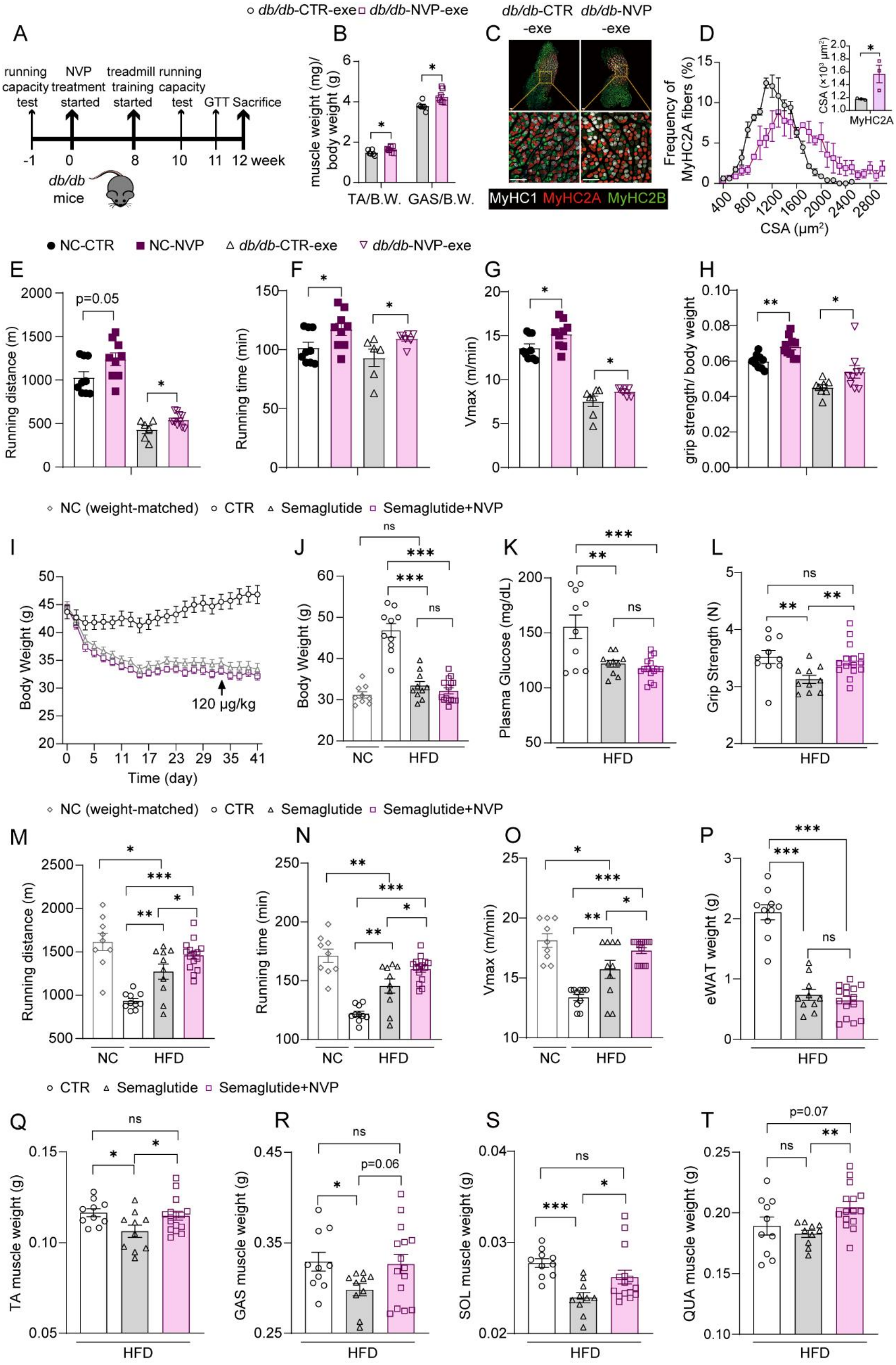
Pharmacological inhibition of EphB4 promoted muscle mass and mice running capacity. **A.** Schematic diagram of animal experiments. Four-week-old *db/db* mice were orally administered vehicle or the EphB4 inhibitor NVP-BHG712 (10 mg/kg body weight) every day for 12 weeks with 4 weeks of treadmill training from the 8th week. **B.** Muscle weight/body weight value in TA and GAS muscles from 16-week-old *db/db* male mice with NVP treated for 12 weeks and treadmill training for 4 weeks (n=8-10). **C-D.** Representative immunofluorescence-staining images (**C**) of different myosin heavy chain isoforms in GAS muscle from 16-week-old *db/db* male mice with NVP treated for 12 weeks and treadmill training for 4 weeks. Cross-sectional area (**D**) of type2A myofibers were calculated using ImageJ software shown on the right (n=3). Scale bar, 200 μm. **E-G.** Moderate-intensity treadmill endurance running performance. Running distance (**E**), running time (**F**) and the maximum of velocity (**G**) in NVP-treated 24-week-old NC and 16-week-old *db/db* male mice (n=8-10). **H**. Grip strength in NVP-treated for 16 weeks 24-week-old NC and 16-week-old *db/db* male mice (n=8). **I.** Body weight changes of HFD-fed mice receiving vehicle, semaglutide and semaglutide combined with NVP (n=10-15). **J.** Body weight of NC-fed control mice, HFD-fed mice receiving vehicle, semaglutide and semaglutide combined with NVP for 6 weeks (n=10-15). **K.** Plasma glucose level from HFD-mice receiving vehicle, semaglutide and semaglutide combined with NVP for 5 weeks (n=10-15). **L.** Grip strength from HFD-fed mice receiving vehicle, semaglutide and semaglutide combined with NVP for 4 weeks (n=10-15). **M-O**. Moderate-intensity treadmill endurance running performance. Running distance (**M**), running time (**N**) and the maximum of velocity (**O**) in NC (weight-matched) mice and HFD-fed mice receiving vehicle, semaglutide and semaglutide combined with NVP for 5 weeks (n=10-15). **P-T.** Tissue weights of eWAT (**P**), TA (**Q**), GAS (**R**), SOL (**S**), QUA (**T**) in HFD-fed mice receiving vehicle, semaglutide and semaglutide combined with NVP for 6 weeks (n=10-15). Data are expressed as mean ± SEM. Statistical significance was evaluated using Student’s two-tailed t-test. *p<0.05, **p<0.01, ***p<0.001.

Consistent with these phenotypic changes, NVP treatment substantially elevated IGF1R and InsR protein abundance in skeletal muscle (**Figure S7F, S7G**). We also examined mTOR phosphorylation and found that NVP significantly enhanced mTOR activation (**Figure S7F, S7H**). Downstream signaling indicated improved skeletal muscle responsiveness to IGF1, reflected by higher pS6/S6 and pS6K/S6K ratios in NVP-treated mice relative to controls (**Figure S7F, S7I**). Immunofluorescence imaging verified that NVP expanded the IGF1R-positive area within skeletal muscle and recapitulated our prior observation that IGF1R predominantly colocalized with MyHC2A-positive fibers, with minimal overlap in MyHC2B-positive fibers (**Figure S7J-K**). Following 16 weeks of NVP exposure, acute intraperitoneal IGF1 challenge confirmed enhanced IGF1 sensitivity in skeletal muscle from NC mice receiving NVP (**Figure S7N-O**). Plasma IGF1 concentrations remained unchanged upon NVP treatment (**Figure S7P**). An oral glucose tolerance test (OGTT) revealed improved glucose tolerance in NVP-treated *db/db* mice (**Figure S7Q-R**). In addition, NVP increased skeletal muscle glycogen content (**Figure S7S**). In summary, NVP combined with exercise training in *db/db* mice augmented muscle mass, endurance performance and grip strength; these beneficial effects were mediated by upregulation of skeletal muscle IGF1R.

Semaglutide has attracted tremendous attention due to its anti-obesity effects. However, semaglutide treatment is frequently accompanied by skeletal muscle wasting(Tinsley and Heymsfield, 2024). We therefore tested whether co-administration of NVP with semaglutide could rescue semaglutide-triggered muscle loss and functional deterioration. The experimental timeline and dosing regimen are summarized in **Figure S8A**. At baseline, HFD-fed mice assigned to different treatment arms showed no differences in body weight, plasma glucose or running capacity (**Figure S8B–F**). Body weight was tracked throughout the treatment period (**Figure 7I**). Relative to vehicle controls, HFD-fed mice receiving semaglutide monotherapy or semaglutide plus NVP displayed reduced body weight and lower plasma glucose concentrations (**Figure 7J-K**). Notably, semaglutide alone impaired grip strength, whereas NVP co-treatment reversed this deficit (**Figure 7L**). Moderate-intensity treadmill assays demonstrated greater running distance, longer running time and higher maximal velocity in the semaglutide + NVP group compared with the semaglutide-alone group (**Figure 7M-O**). Adipose and skeletal muscle tissues were harvested after 5 weeks of intervention. While both semaglutide monotherapy and combination treatment reduced eWAT weight (**Figure 7P**), only the combined regimen prevented the semaglutide-driven decline in muscle mass (**Figure 7Q-T**).

Collectively, these results demonstrated that the EphB4 inhibitor NVP alleviated semaglutide-induced muscle wasting and restored running performance and skeletal muscle mass.

## Discussion

Our findings demonstrated that obesity increased muscle EphB4 levels in both mouse and human (**Figure 1A-C**), whereas exercise reduced muscle EphB4 levels in both NC and HFD-fed mice (**Figure 1E-I**). EphB4 interacted with IGF1R and promoted its degradation. Consistently, IGF1R degradation induced by high dose insulin was prevented in *EphB4* KO cells (**Figure S5M**). Skeletal muscle-specific *EphB4* deletion enhanced muscle function and increased muscle mass. Inhibition of EphB4 using NVP alleviated semaglutide-induced muscle loss and muscle function impairment.

InsR and integrin αvβ3 represent two well-characterized IGF1R-associated membrane molecules in skeletal muscle. InsR forms hybrid receptors with IGF1R to rewire ligand sensitivity(Slaaby, 2015), whereas integrin αvβ3 acts as a positive signaling co-partner of IGF1R(Takada et al., 2026). Unlike these positive regulators, EphB4 functioned as a new coreceptor of IGF1R that promoted IGF1R degradation. The interaction between EphB4 and IGF1R was confirmed in C2C12 and human myoblasts (**Figure 6A-C**). We further mapped this interaction: IGF1R bound the tyrosine kinase domain of EphB4, whereas EphB4 interacted with the β-chain of IGF1R (**Figure S5E-F**).

Obesity induces a shift in skeletal muscle fiber composition from an oxidative to a glycolytic phenotype. Oxidative fibers (type I/IIa) are rich in mitochondria and rely on oxidative metabolism to sustain contraction and glucose homeostasis, whereas glycolytic fibers (type IIx/IIb) depend largely on anaerobic glycolysis with limited oxidative capacity. The loss of oxidative fibers in obesity contributes to muscle metabolic inflexibility and insulin resistance(Serrano et al., 2023). Our qPCR and SDH staining results demonstrated that *EphB4* MKO mice exhibited an increased proportion of oxidative muscle fibers (**Figure 3A–C**). This phenotypic alteration was possible mediated by activation of the p38 – PGC1α signaling axis (**Figure 4O-R**) which has been reported to regulated by IGF1R signaling and improve endurance performance during moderateintensity treadmill running test(Roth et al., 2009; Shan et al., 2022).

Obesity triggers hyperinsulinemia, as reported previously(Liu et al., 2022) and observed here (**Figure S5I**). Clinical data indicate that adjusted IGF1 levels in obese populations follow a U-shaped distribution, correlating with BMI, disease severity, and other biomarkers(Hu et al., 2024). Our results showed that plasma IGF1 increased about 1.4-fold after 24 weeks of HFD feeding (**Figure 6I**). Nevertheless, circulating insulin concentrations rose far more markedly (more than 8-fold change) (**Figure S5I**) than IGF1 in obese mice. As mentioned earlier, InsR and IGF1R share a high degree of structural homology, and their ligands can cross-bind to either receptor. We therefore propose that hyperinsulinemia contributes to obesity-associated muscle loss. Hyperinsulinemia arises as a compensatory response of pancreatic β-cells to underlying insulin resistance; thus, insulin resistance serves as the upstream driver of sarcopenic obesity.

We found that EphB4 inhibits the IGF1R–InsR interaction and IGF1R homodimerization while promoting IGF1R degradation, thereby disrupting downstream signaling cascades. The functional improvements observed in both EphB4 MKO and NVP-treated mice are therefore consistent with the involvement of both IGF1R and InsR (**Figure 6O, S7F**). We propose that EphB4/IGF1R signaling mediates obesity-induced skeletal muscle atrophy. Supporting this mechanistic node, prior studies have demonstrated that skeletal muscle-specific deletion of InsR and IGF1R has been shown to reduce myofiber cross-sectional area and impaired mitochondrial function and glucose tolerance(Bhardwaj et al., 2021; O’Neill et al., 2015).

Obesity is a prominent risk factor for skeletal muscle atrophy and dysfunction, both of which are associated with falls, frailty and increased mortality. Notably, semaglutide, a highly effective GLP-1 receptor agonist for weight management, has been reported to induce muscle wasting, which can impair daily activities, exercise capacity and skeletal muscle function(Conte et al., 2024). This has spurred interest in the development of anti-obesity therapies that preserve or even enhance muscle mass(Arnold, 2024). Current strategies for skeletal muscle atrophy include TNF-α inhibitors and activin type IIB receptor antagonists such as bimagrumab. Bimagrumab co-administration mitigates semaglutide-associated lean mass loss, yet gains in physical function (e.g., 6-minute walk performance) remain modest in sarcopenic patients(Kanbay et al., 2024; Nunn et al., 2024). Consistently, combined myostatin and activin A blockade prevents semaglutide-induced muscle wasting and increases lean mass after long-term intervention, but functional assessments are understudied(Mastaitis et al., 2025). Likewise, apitegromab spares lean mass during tirzepatide-induced weight loss by selectively inhibiting myostatin, with assessments of mitochondrial oxidative function absent from these trials(Pratley et al., 2026). Our research demonstrated that the *EphB4* MKO and NVP combined with semaglutide not only enhanced muscle mass but also exerted a significant improvement in muscle function and exercise capacity, two key determinants of muscle health(Vainshtein et al., 2026). These effects were accompanied by increased IGF1R protein abundance in skeletal muscle and enhanced activation of p38–PGC-1α and mTOR signaling pathways. Thus, our findings highlight EphB4 as a promising therapeutic target for simultaneously improving skeletal muscle function and mass.

## Limitations

Our results found obesity upregulated muscle EphB4 levels in both human and mice and exercise decreased muscle EphB4 levels. But we did not address the molecular mechanisms by which obesity and exercise regulate EphB4 expression levels in skeletal muscle. This study validated the interaction between EphB4 and IGF1R in C2C12 myoblasts, human myoblasts, and human skeletal muscle and hyperinsulinemia enhanced this interaction in C2C12 myoblasts, we did not validate this in human clinical samples.

## Animal experiments

All animal studies were conducted according to protocols approved by the Animal Experiment Ethics Committee of the Chinese Academy of Medical Sciences and all procedures followed the guidelines of the Institutional Animal Care and Use Committees of the Chinese Academy of Medical Sciences. All animal procedures were consistent with the ARRIVE (Animal Research: Reporting of *In Vivo* Experiments) guidelines. All mice were maintained in a pathogen-free environment on a 14h-10h light-dark cycle at temperatures of 21-23℃ with 50-60% relative humidity and all mice had free access to standard chow (chow diet, Beijing HFK Bioscience, 1035) and water. The HFD was a rodent diet containing 60% kcal fat (Research Diets, D12492). All mice were C57BL/6 genetic background and all experiments used male mice. *EphB4* skeletal muscle-specific knockout (*EphB4* MKO) mice were generated by crossing the *EphB4* flox mice (floxed exon 1) with mice expressing Cre recombinase under the control of myosin light chain 1f (*MLC1f*) promoter(Bothe et al., 2000). *db/db* male mice were purchased from GemPharmatech.LLC. Male C57BL/6 J mice were purchased from GemPharmatech.LLC.

### Cell culture

C2C12 myoblasts were cultured in DMEM with high glucose (Gibco, 12800-017) containing 10% fetal bovine serum, 1% penicillin-streptomycin (Gibco, 15140122) and 1% Glutamax (Gibco, 35050061). When C2C12 myoblasts reached 70-90% confluence, they were cultured in DMEM with high glucose containing 2% horse serum (Gibco, 16050130), 1% penicillin-streptomycin and 1% Glutamax. Cells were cultured at 37℃, 5% CO_2_. Human muscle myoblast (YS250851) was purchased from Shanghai Yaji Biotechnology Company and cultured in specialized medium (YS250851M).

### Human muscle samples

Human skeletal muscle was approved by the First People’s Hospital of Lianyungang City (Approval number: LW-20180321001). Relative patients information: 1) male, 37 years old, body weight 100 kg, height 1.79 m, BMI 31.21; 2) female, 18 years old, body weight 100 kg, height 1.68 m, BMI 35.21.

### Moderate-intensity treadmill running capacity test

NC and HFD-fed mice were tested under different methods. For NC-fed mice, they were acclimated to the treadmill for two consecutive days at 5 m/min for 5 min and 10-12 m/min for 10 min. For running capacity test, mice were fast for 2 hours and then subjected to 8 m/min for 20 min, 10m/min for 20 min, 12 m/min for 20 min. Then the speed increased to 15 m/min by 1 m/min every 10 min, and the speed increased to 23 m/min by 1 m/min every 5 min until exhaustion. The treadmill was set at 10-degree inclination. For HFD-fed mice, mice were subjected to a treadmill exercise protocol with a 5-degree incline. Day 1 (acclimation): Gradual speed increase from 0 to 5 m/min for 10 min, followed by 7 m/min for 5 min. Day 2 (acclimation): Gradual increase to 6 m/min for 10 min, then 10 m/min for 5 min. Day 3 (test): After a 2-hour fast, mice underwent a moderate-intensity endurance test starting at 6-8 m/min (ramping up over 10 min), followed by 1 hour at this speed. The speed was then incrementally increased by 2 m/min every 20 min until exhaustion. Exhaustion was defined as the point where mice could no longer maintain pace despite gentle prodding. Total running time and distance were recorded. Exercise capacity testing in *db/db* mice (pre- and post-NVP-treatment). Pre-NVP-treatment test was identical to the HFD-fed mouse protocol described above. Post-treatment test: Following treatment administration, mice were acclimated to the treadmill (5° incline) for 2 days: Day 1 (acclimation): 3 m/min for 10 min, then 5 m/min for 5 min. Day 2 (acclimation): 3 m/min for 10 min, then 6 m/min for 5 min. Day 3 (test): After a 2-hour fast, mice were subjected to a modified endurance test starting at 4 m/min (ramping up over 10 min), followed by 1 hour at this speed. The speed was incrementally increased by 2 m/min every 20 min until reaching a maximum speed of 9 m/min, which was maintained until exhaustion. All treadmill tests were conducted under standardized laboratory conditions. Exhaustion was determined when mice remained on the shock grid for >5 consecutive seconds despite gentle encouragement.

### Treadmill Exercise Training in Mice

For NC-fed mice, moderate-intensity treadmill training was performed daily (6 days per week) for 4 consecutive weeks. The training protocol consisted of a 1-hour daily session, with the speed gradually increasing from 0 to 12 m/min. After the 4-week training period, skeletal muscles were harvested for subsequent experiments.

Mice fed a HFD underwent low-intensity treadmill training for 3-4 consecutive weeks (6 days per week), with a daily training duration of 45 minutes. The running speed was gradually increased to 6–8 m/min. After training, mice were fasted for 6 hours before tissue collection.

For *db/db* mice that had received NVP-BHG712 administration for 8 weeks, both groups underwent low-intensity treadmill training for 4 weeks while continuing to receive intragastric administration of NVP-BHG712. The trained mice were subjected to 30 minutes of daily exercise at a constant speed of 3 m/min throughout the training period.

### Mouse Grip Strength Test

Mice were placed on a grip strength meter with all four limbs securely grasping the test bar. Once the mice were stable, their tails were gently pulled backward, and the maximum grip strength value was recorded. Grip strength measurements were performed every 10 minutes, with 3–7 replicate recordings obtained for each mouse.

### Glucose tolerance test and insulin tolerance test

Glucose Test Strip Method: After a 6-hour fasting period (water ad libitum), mice were weighed, labeled, and subjected to tail tip snipping (∼1 mm) for blood collection. The first drop of blood was discarded, and subsequent drops were applied to glucose test strips (ACCU-CHEK®) for baseline fasting glucose measurement. For insulin tolerance tests (ITT), mice received intraperitoneal (i.p.) injections of insulin (0.3 IU/kg for normal diet; 0.4 IU/kg for HFD mice). For glucose tolerance tests (GTT), glucose solution (2 g/kg) was administered via oral gavage or i.p. injection. Timing commenced upon completion of the first injection/gavage, with subsequent animals processed at 30-second intervals. Blood glucose levels were measured at 15, 30, 60, 90, and 120 minutes post-intervention using the same tail tip sampling method.

GOD Enzymatic Assay Method: Following a 6-hour fast, pre-labeled 1.5 mL microcentrifuge tubes containing 45 μL of 0.1% NaF/0.9% NaCl solution were prepared. Blood collection was performed as above, with the first drop discarded. Approximately 5 μL of blood was transferred from a clean acrylic surface into the prepared tubes using a micropipette, mixed thoroughly. Post-experiment, samples were centrifuged at 6000 rpm for 1 minute. Supernatant (20 μL) was transferred to a 96-well plate, followed by addition of 180 μL GOD-POD reagent (Sigma-Aldrich®). Standard curves were generated using glucose standards (0, 4, 10, 20-fold dilutions of 1 g/L stock). Plates were incubated at 37°C for 40 minutes with gentle shaking (200 rpm), and absorbance was measured at 505 nm using a microplate reader (BioTek®). Glucose concentrations were calculated against the standard curve.

### AAV-Mediated EPHB4 overexpression to TA muscle

Male C57BL/6J mice (8 weeks old) were anesthetized via intraperitoneal injection of 112.3 mM tribromoethanol (0.1 mL/10 g body weight). Following anesthesia, hair was removed from the TA muscle region using a depilatory cream to expose the skin. A total of 20 μL of myoAAV-EphB4 viral solution (diluted in sterile saline to a final titer of 2.3×10¹¹ vg/mL) was injected into the TA muscle using a microsyringe. The injection was divided into three equal aliquots (6.67 μL each) delivered to the superior, middle, and inferior regions of the muscle. The contralateral TA muscle received an identical injection. Control mice were injected with 20 μL of myoAAV-Ctrl viral solution (diluted in saline to a final titer of 2.3×10¹¹ vg/mL) using the same protocol. All AAV vectors were driven by the MHCK promoter to ensure skeletal muscle-specific expression(Tabebordbar et al., 2021). Mice were allowed to recover and overexpress for 8 weeks before undergoing skeletal muscle function tests.

### NVP-BHG712 Administration Experiment

Preparation of NVP-BHG712 Suspension: Fifty milligrams of NVP-BHG712 powder (stored at −80 °C) were weighed and transferred into a mortar. A small drop (approximately 20 μL) of Tween 80 was added, and the powder was thoroughly mixed with Tween 80 using a pestle until a viscous, white paste formed. Subsequently, biphasic water was added stepwise in small volumes with continuous stirring until a uniform suspension was achieved. The final volume was adjusted to 50 mL with biphasic water. The control solution was prepared by thoroughly mixing 50 mL of biphasic water with a small drop (approximately 20 μL) of Tween 80. Both the NVP-BHG712 suspension and the control solution were stored at 4 °C and used within one week. Before each administration, the NVP-BHG712 suspension was mixed thoroughly by repeated inversion and administered via oral gavage once daily at a dose of 10 mg/kg body weight (0.1 mL per 10 g body weight). *db/db* mice received NVP administration starting at 4 weeks of age for a duration of 12 weeks before tissue collection. NC mice received NVP administration starting at 8 weeks of age for a duration of 14 weeks before tissue collection.

### Semaglutide and NVP-BHG712 Administration Experiment

Preparation of semaglutide working solution: Semaglutide powder (MCE, HY-114118A) was centrifuged at 12000 rpm for 1 min at room temperature. Tris-buffered saline with Tween-20 was prepared containing 0.05 M Tris, 0.138 M NaCl, 0.0027 M KCl and 0.05% Tween-20; the pH was adjusted to 7.4, followed by filter sterilization using a 0.22 μm filter. Three milliliters of Tris-buffered saline with Tween-20 solution were added to each vial of semaglutide powder, and the mixture was vortexed at 1000 rpm to prepare a stock solution at 0.667 mg/mL, which was then aliquoted into 8-tube strips. Working solutions were prepared freshly on the day of use. For the 12 μg/mL working solution, 107 μL of stock solution was mixed with 5893 μL of normal saline and vortexed. For the 24 μg/mL working solution, 214 μL of stock solution was mixed with 5786 μL of normal saline and vortexed. Semaglutide was administered subcutaneously once daily. Animals received 60 μg/kg (50 μL per 10 g body weight) for 33 days and 120 μg/kg (50 μL per 10 g body weight) for 11 days. NVP-BHG712 suspension was prepared as described above. Briefly, 100 mg of NVP-BHG712 powder was formulated to a final volume of 33.3 mL biphasic water. The suspension was administered via oral gavage once daily at a dose of 15 mg/kg body weight (50 μL per 10 g body weight) for 44 days, and tissues were collected at the end of treatment.

### Lipid Extraction from Mouse Quadriceps or Liver Tissue

Frozen tissue samples (quadriceps or liver) stored at −80°C were transferred to liquid nitrogen, weighed, and placed into 2 mL microcentrifuge tubes. Pre-cooled PBS (600 μL) was added, and tissues were homogenized thoroughly using a tissue grinder. Lipid extraction was performed by adding 800 μL of chloroform: methanol (2:1, v/v) solution, followed by vigorous inversion to mix. Samples were centrifuged at 3,000 rpm for 10 minutes to separate phases (upper aqueous phase, lower organic phase). The lower organic phase was carefully transferred to a new 1.5 mL tube. The remaining aqueous phase was re-extracted with an additional 800 μL of chloroform: methanol solution, repeating the mixing and centrifugation steps. Combined organic phases were washed with 400 μL of double-distilled water, mixed, and centrifuged again. The purified organic phase was collected and evaporated to dryness using a rotary evaporator. Dried lipids were reconstituted in 100 μL of PBS containing 5% Triton X-100, with sonication assistance if necessary, and stored at −20°C until analysis with commercial lipid assay kits.

### Western blotting

Homogenization of both cell cultures and skeletal muscle specimens was performed in ice-cold RIPA buffer (Beyotime, P0013B) freshly supplemented with protease and phosphatase inhibitors. Lysates were analyzed via western blotting with primary antibodies specific for the indicated proteins. The primary antibodies were against EphB4 (Abcam, Ab254301; CST, 14960), IGF-I Receptor β (CST, 3027), MyHC (DSHB, MF20), MyHC1 (DSHB, BA-D5), MyHC2A (DSHB, SC-71), MyHC2B (DSHB, BF-F3), MyHC2X (DSHB, 6H1), Puromycin (DSHB, PMY-2A4), Phospho-Akt (Ser473) (CST, 4060), Akt (CST, 4691), Insulin Receptor β (CST, 3025), PGC1α (Abcam, ab72230), total OXPHOS (Abcam, ab110413), Phospho-p38 MAPK (Thr180/Tyr182) (CST, 4511), p38 MAPK (CST, 8690), mTOR (CST, 2983), Phospho-mTOR (CST, 5536), S6 Ribosomal Protein (CST, 2217), Phospho-S6 (Ser235/236) (CST, 2211), p70 S6 Kinase (CST, 9202), Phospho-p70 S6 Kinase (Thr389) (CST, 9234), Glycogen Synthase (CST, 3893), Phospho-Glycogen Synthase (Ser641) (CST, 3891), GSK-3β (CST, 12456), pGSK3β (Ser9) (CST, 5558), FoxO1 (CST, 2880), Phospho-FoxO1 (CST, 9461), AMPKα (CST, 5831), Phospho-AMPKα (Thr172) (CST, 2535), p44/42 MAPK (Erk1/2) (CST, 4695), Phospho-p44/42 MAPK (Erk1/2) (Thr202/Tyr204) (CST, 4370), Ubiquitin (CST, 3933), Tublin (Proteintech, 66240-1-Ig), Hsp90 (Proteintech, 60318-1-Ig), GAPDH (Proteintech, 60004-1-Ig), Myc (Proteintech, 60003-1-Ig), HA (MBL, 561), Flag (MBL, M185). The secondary antibodies were Alexa Fluor 647 goat anti-mouse IgG2b (Invitrogen, A21242), Alexa Fluor 568 goat anti-mouse IgG1 (Invitrogen, A21124), Alexa Fluor 488 goat anti-mouse IgM (Invitrogen, A21042), Alexa Fluor 488 goat anti-mouse IgG (Invitrogen, A11029), Alexa Fluor 546 goat anti-rabbit IgG (Invitrogen, A11035), Goat Anti-Mouse IgG (H&L)-HRP Conjugated (EASYBIO, BE0102), Mouse anti-Rabbit IgG (Light Chain specific), HRP (EASYBIO, BE0101). Protein bands were quantified by densitometry using ImageJ 2.0.0 software. Phosphorylated protein levels were normalized to total protein, and data are presented as mean ± SEM of arbitrary units from three independent experiments (*p < 0.05, **p < 0.01 vs. control).

### RNA isolation and qPCR

Muscles or other tissues (e.g. heart, liver and eWAT) were homogenized in TRIzol (Invitrogen, 15596026) and incubated with chloroform. RNA concentration was measured using Nanodrop spectrophotometer (DeNovix, Ds-11 spectrophotometer) and first-strand complementary DNA was synthesized using High-Capacity cDNA Reverse Transcription Kit (Applied Biosystem, 4368813). Real-time qPCR was performed in a 20μl system using SYBR Green qPCR Master Mix (Bimake, B21230) with QuantStudio 3 (Applied Biosystems). RNA expression was normalized to the housekeeping gene *36B4.* The primers used are listed in Table1.

### Two-round immunoprecipitation

Progress was same as previous describe(Liu et al., 2022). Flag-IGF1R, EPHB4-HA and AP2A1 were expressed in HepG2 cells with different combination pattern.

### Proximity ligation assay (PLA)

Proximity ligation assay (PLA) was performed following the manufacturer’s instructions (Sigma-Aldrich, DUO92101-1KT). C2C12 myoblasts were co-transfected with Flag-IGF1R and HA-EPHB4 constructs. Primary antibodies against Flag (Sigma-Aldrich, F1804, 1:100 dilution) and HA (MBL, 561, 1:100 dilution) were used to detect the interaction between IGF1R and EPHB4. Fluorescent signals were visualized using a Zeiss LSM 880 confocal microscope equipped with a 63× oil-immersion objective.

### gRNA Design and Flow Cytometric Sorting

gRNA sequences targeting Exon 1/2 of the EphB4 gene in rats and mice were designed using the CRISPick online tool. These gRNA sequences were inserted into the pSpCas9(BB)-2A-Puro (PX459) plasmid. A total of five gRNA-containing plasmids (each harboring a GFP tag) were co-transfected into C2C12 and L6 cells. At 24 hours post-transfection, GFP-positive single cells were isolated using flow cytometric single-cell sorting. The sorted cells were further cultured, and their EphB4 knockout efficiency was evaluated. Cells with high knockout efficiency were selected for subsequent experiments.

### Glucose Uptake Assay in Differentiated L6 Myotubes

L6 cells were seeded in 24-well plates. L6 *EphB4* knockout (KO) and EPHB4-overexpressing cells were cultured following the aforementioned protocol until they differentiated into myotubes at day 6. Glucose uptake was measured using a glucose uptake assay kit (Promega, J1342), with the following steps: Differentiated myotubes were starved overnight in low-glucose, serum-free DMEM supplemented with 0.25% BSA. The next day, cells were washed twice with 1× PBS and stimulated with serum-free medium containing 100 nM insulin for 1 hour. All subsequent steps were performed under light-protected conditions. A 0.1 mM 2-deoxyglucose (2-DG) solution was prepared in 1× PBS. After removing the culture medium, 250 μL of the 2-DG solution was added to each well, and the reaction was incubated at 25°C in a metal bath for 30 minutes. The reaction was terminated by adding 125 μL of Stop Buffer to each well; cells were detached and lysed by pipetting up and down. A 75 μL aliquot of the lysate was transferred to a white opaque 96-well plate, followed by the addition of 25 μL of Neutralization Buffer to each well. Then, 100 μL of the prepared 2-DGP Detection Reagent was added to each well, and the plate was incubated at 25°C in a metal bath with shaking at 200 rpm for 2 hours. After incubation, luciferase fluorescence intensity was measured using a microplate reader. For normalization, BCA protein quantification was performed. Specifically, 75 μL of the cell lysate (after adding Stop Buffer) was mixed with 25 μL of Neutralization Buffer, and this mixture was used for protein quantification.

### Glycogen level detection

Collect 40–70 mg of quadriceps muscle and record the muscle weight. Transfer the tissue into a 2 mL Axygen EP tube, then add 375 μL extraction solution. Heat the tube in a boiling water bath for 20 min. Every 5 min, shake the tube (held in a floating rack with forceps) for 10 s to achieve thorough mixing. Once the tissue is fully dissolved, remove the tube and cool it to room temperature. Centrifuge the sample at 8000 rpm and 25 °C for 10 min. Collect the supernatant and measure its volume with a pipette. Transfer the supernatant to a 5 mL EP tube and dilute it with distilled water to a final volume of 2.5 mL. Subsequent measurements were performed in accordance with the manufacturer’s instructions. Glycogen detection kit was purchased from Solarbio (BC0345).

### Bio-layer interferometry (BLI) assay

Bio-layer interferometry (BLI) was performed to determine IGF1R-EPHB4 binding affinity. His**/**GST -tagged IGF1R (aa 954-1367) was purchased from Sino Biological (10164-H20B1), and EPHB4 (Val555–Tyr987) was expressed in *E.coli* and purified. IGF1R-GST was immobilized onto GST biosensors (Sartorius, 17-0019). Using a ForteBio Octet BLI system at 30°C, EPHB4 was applied in a concentration gradient to measure real-time binding responses.

### Mitochondrial Oxidative Phosphorylation Assay Procedures

For cell plating, 100 μL of culture medium containing 5000 cells was inoculated into each well, which was then left to stand at room temperature in a laminar flow hood for 1 hour before being transferred to a culture incubator. C2C12 *EphB4* KO cells and EPHB4 overexpressing cells were processed following the same procedure as described above, resulting in C2C12 myofibers that had differentiated for 4 days. The mitochondrial oxidative phosphorylation assay was performed using a mitochondrial oxidative phosphorylation assay kit, with the specific operations as follows: The probe was hydrated one day before the assay. 1 mL of XF calibration solution was added to each well of the hydration plate, and the plate was placed in a 37°C CO₂-free incubator for overnight hydration. On the next day, the detection solution containing 1 mM pyruvate, 2 mM glutamine, and 5 mM glucose was prepared and preheated in a 37°C incubator. The cells were washed with the preheated detection solution, and finally, 500 μL of the detection solution was added to each well. The plate was then placed in a 37°C CO₂-free incubator for 45-60 minutes of incubation. Drug preparation and addition: The final concentration of Oligomycin was 1.5 μM, and 56 μL of 15 μM Oligomycin was added to well A; the final concentration of FCCP was 1.5 μM, and 62 μL of 15 μM FCCP was added to well B; the final concentration of Rot/AA was 1.0 μM, and 69 μL of 10 μM Rot/AA was added to well C. Subsequently, the XF Cell Mito Stress Test was conducted on the instrument. Finally, the experimental data were normalized using cell counting or BCA protein quantification for subsequent analysis.

### Protein Synthesis Rate Detection Experiment

C2C12 *EphB4* KO cells and EPHB4 overexpressing cells were subjected to the aforementioned cell culture and related experimental procedures to obtain 4-day differentiated C2C12 myofibers. The differentiated cells were first starved in serum-free medium for 16 hours, followed by treatment with 100 nM insulin for 1 hour. Subsequently, the cells were exposed to 1 μM puromycin for 30 minutes under the continued presence of 100 nM insulin. Finally, the cells were harvested for Western blotting analysis.

**Table 1:**
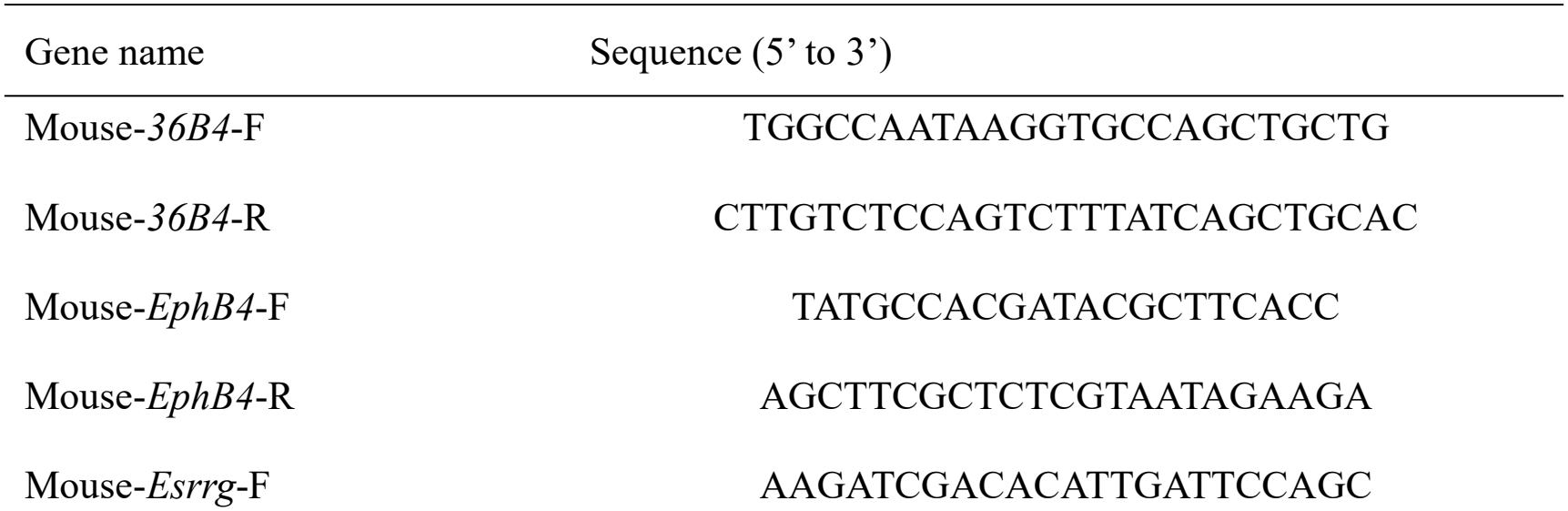
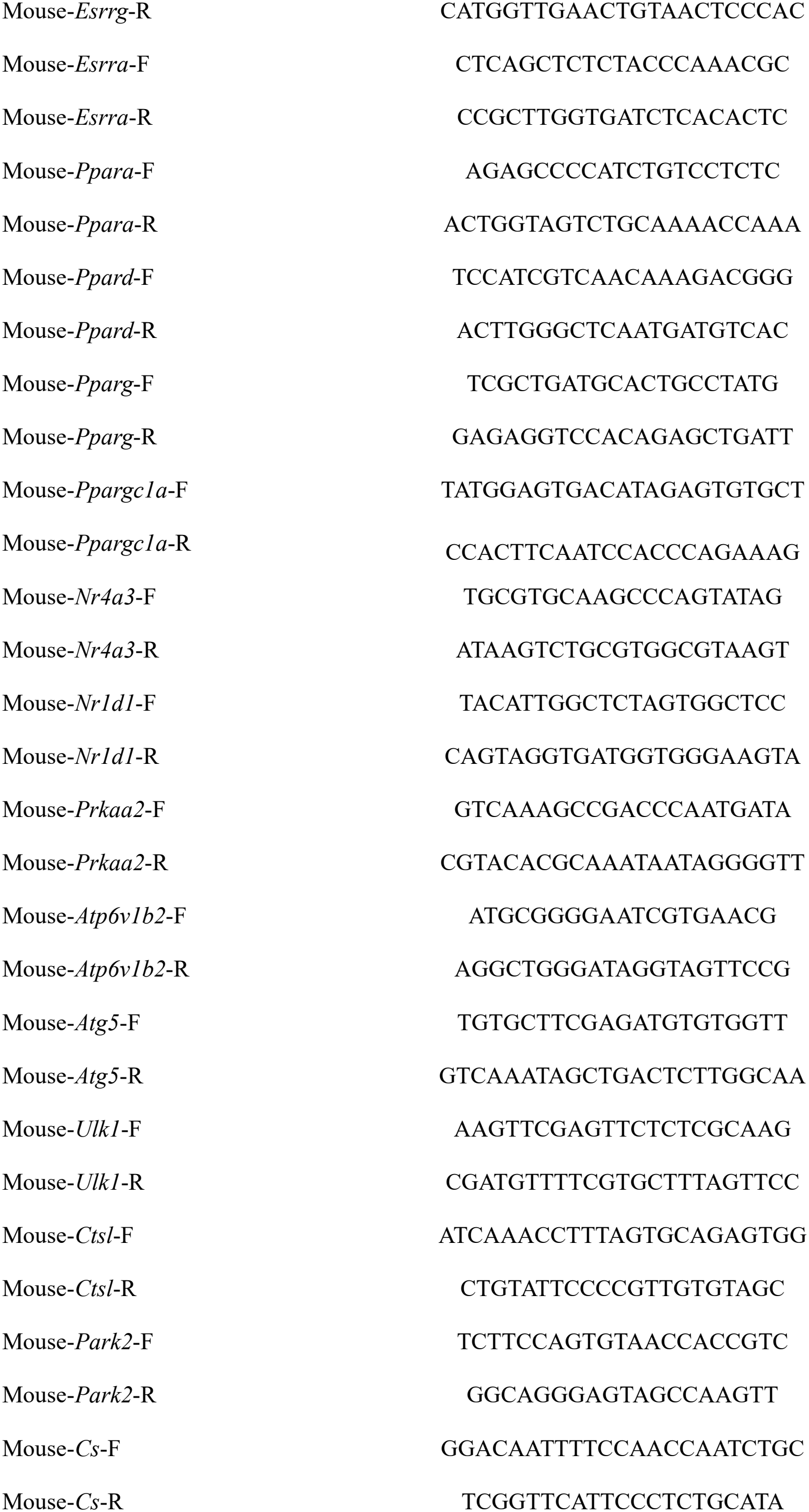
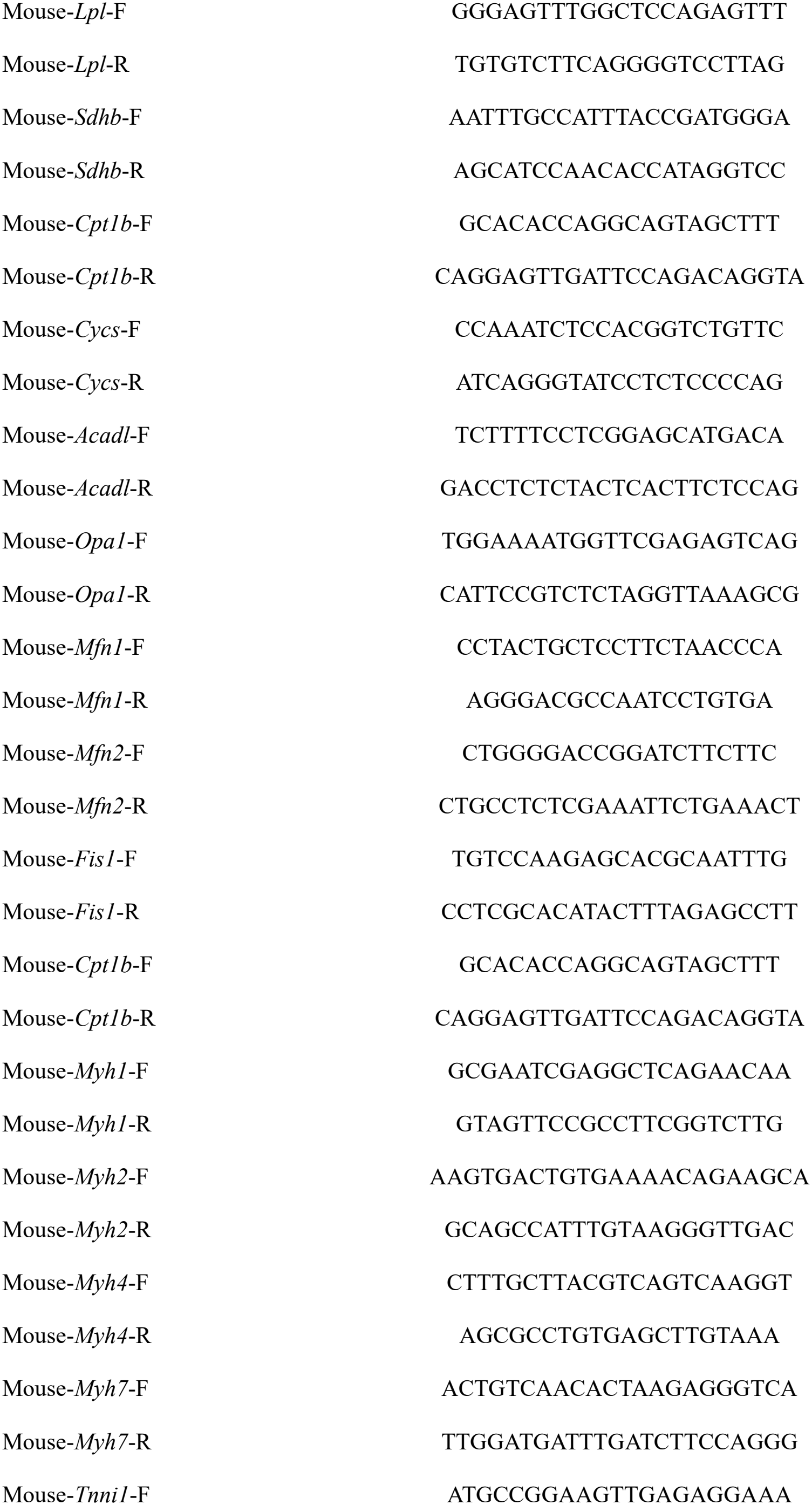
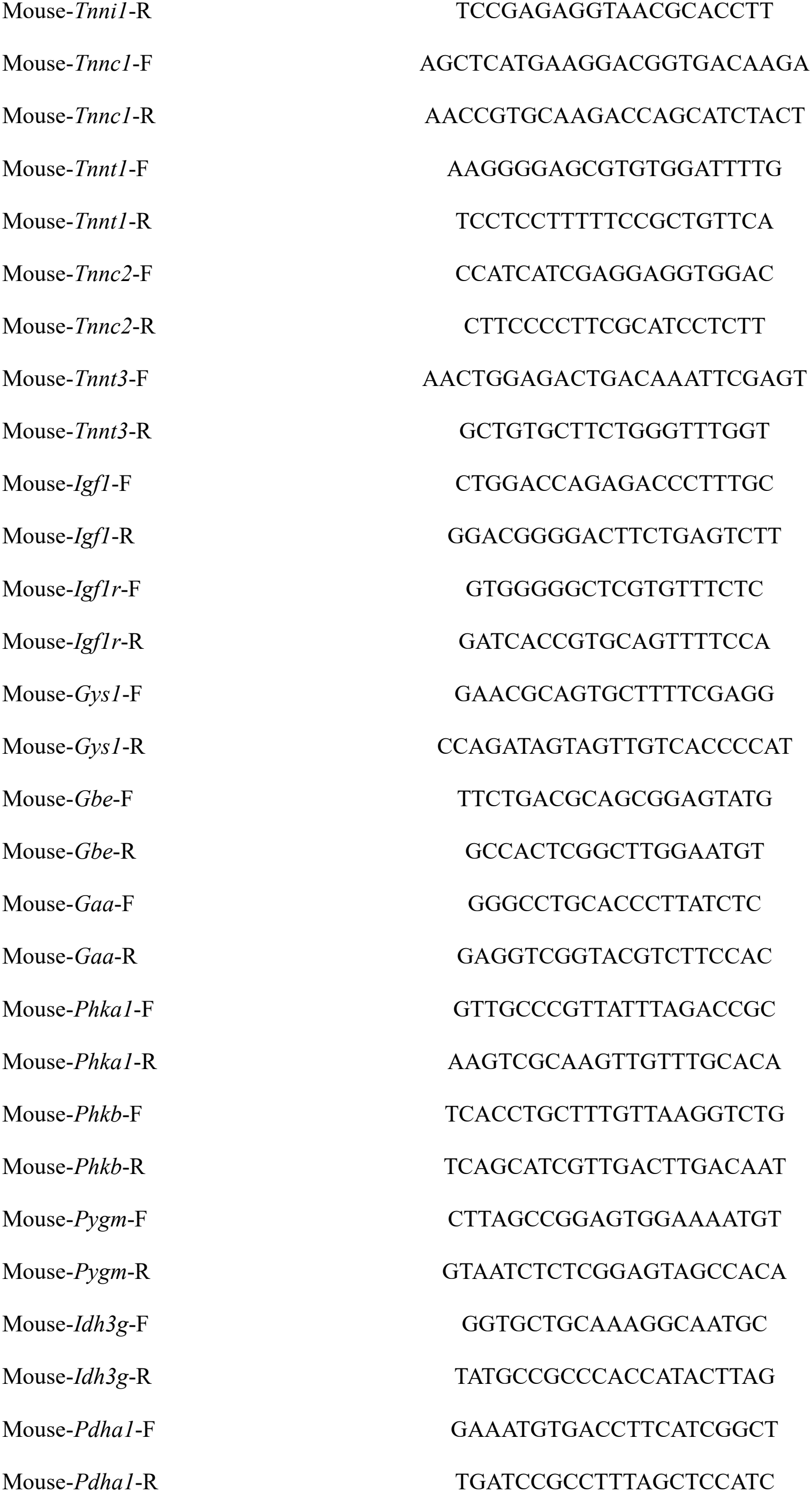
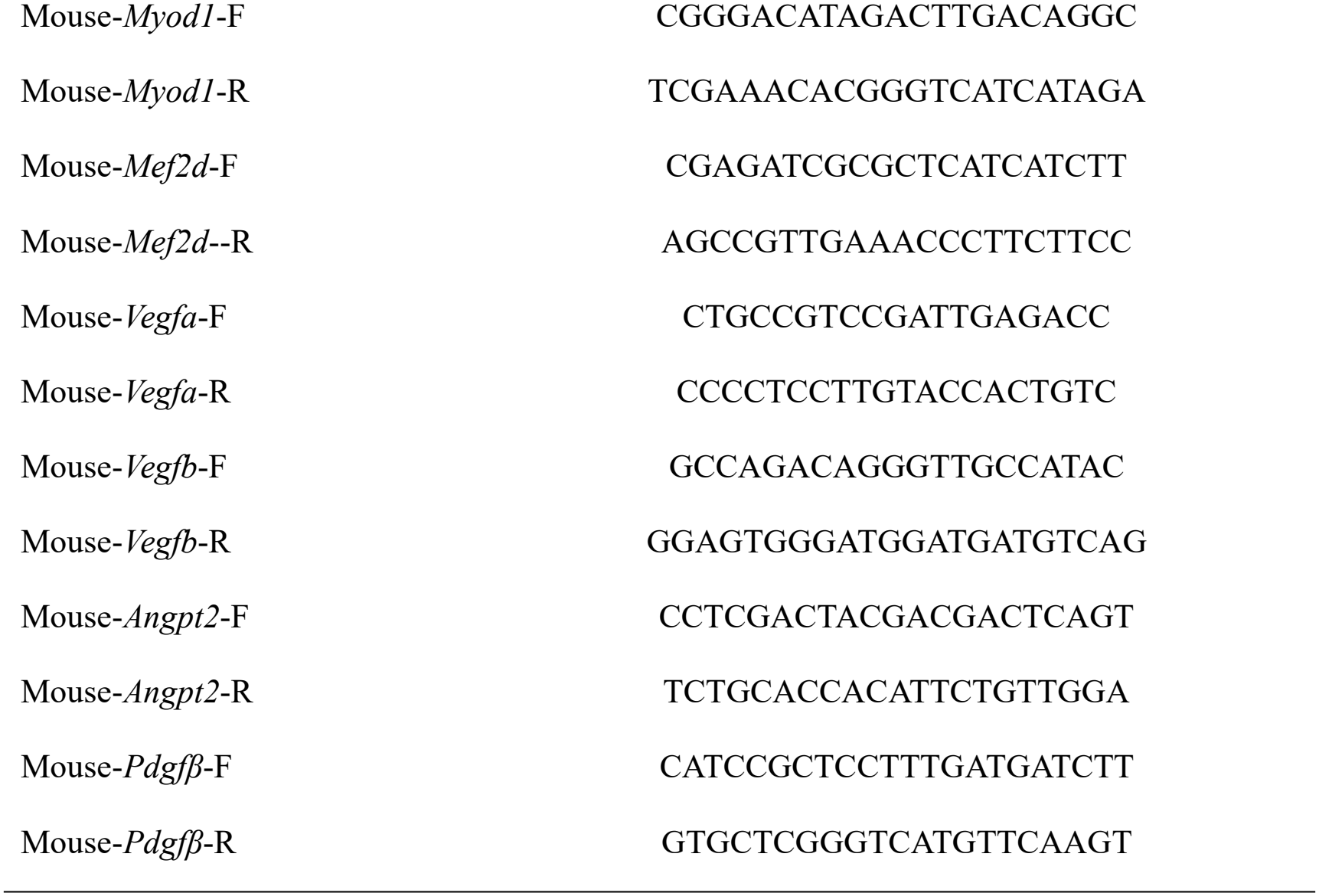
qPCR primers sequence.

## Acknowledgements

This work was supported by grants from CAMS Innovation Fund for Medical Sciences (2024-I2M-TS-015 to P. L., 2026-I2M-SXZX8-07 to P. L. and 2025-I2M-GCC-003 to P. L.), National Natural Science Foundation of China (82525067 to P. L. and 82574478 to X. L.), Beijing Municipal Natural Science Foundation (7252203 to X.L. and Z260014 to P. L. and X. L.), National High Level Hospital Clinical Research Funding (2025-PUMCH-C-041 to P. L. and X. L.), Noncommunicable Chronic Diseases-National Science and Technology Major Project (2025ZD0550100 to P. L.), Fundamental and Interdisciplinary Disciplines Breakthrough Plan of the Ministry of Education of China (JYB2025XDXM609 to P. L. and B. C.), CAMS Innovation Fund for Medical Sciences (2023-I2M-2-006 to P. L.) and Special Funds for State Key Laboratories (0217005 to P. L.).

## Author Contributions

C.Xing, S. Wang and X. Liu performed the overall experiments and analyzed the data. C. Xing and S. Wang constructed mice model and performed the treadmill exercise training. S. Gu, H. Li and D. Lu constructed the related expression plasmids. X. Ji did the analysis of human skeletle muscle, S. Hou, L. Kong, Q. Jiang, W. Fan, L. Zhu, Y. Wan, W. Li, C. Ma and Q. Zhao assisted with the tissue collection and qRT-PCR experiment. P. Li, and X. Liu conceived the project and directed the research. B. Cui and Z. Meng provided constructive advice and directed the research. C. Xing, X. Liu and P. Li. wrote the paper with input from the other authors.

## Supplemental figures

**Figure S1.**
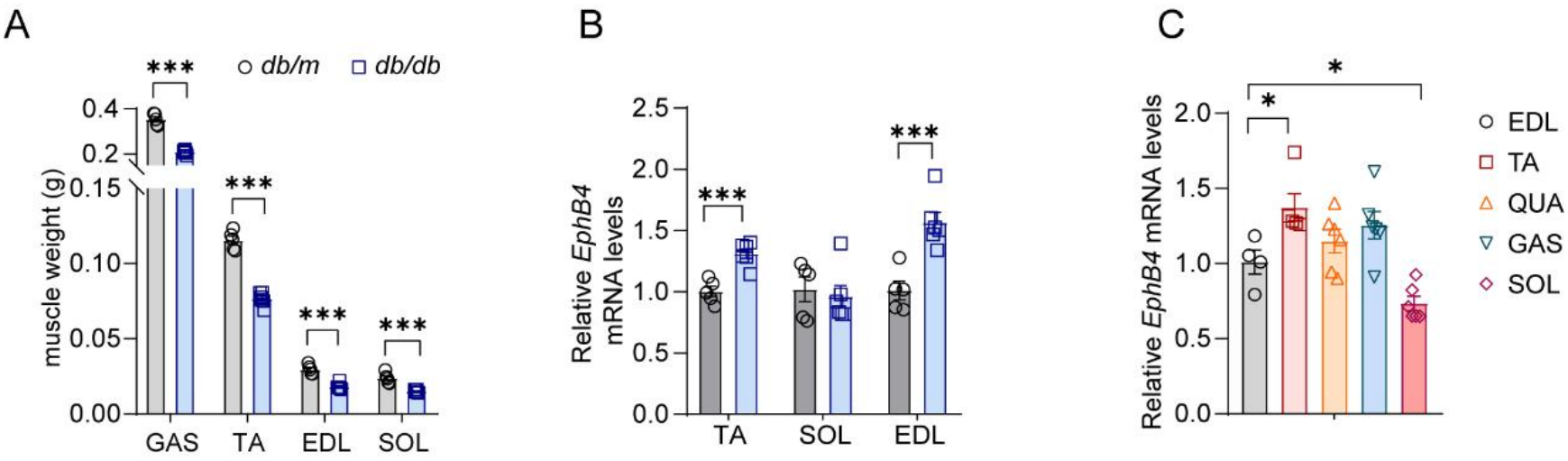
Muscle *EphB4* mRNA levels were elevated in *db/db* mice. **A.** Different muscle weight in 15-week-old *db/m* and *db/db* male mice (n=6). **B**. Relative *EphB4* mRNA level in SOL, TA and EDL muscle in 15-week-old *db/m* and *db/db* male mice (n=4-6). **C.** Relative mRNA level of EphB4 in different muscle tissues (EDL, TA, QUA, GAS, SOL) from 6-week-old C57BL/6J male mice (n=4-6). Data are expressed as mean ± SEM. Statistical significance was evaluated using Student’s two-tailed t-test. *p<0.05, **p<0.01, ***p<0.001. Mb, Myoglobin; Mef2d, Myocyte enhancer factor 2d.

**Figure S2.**
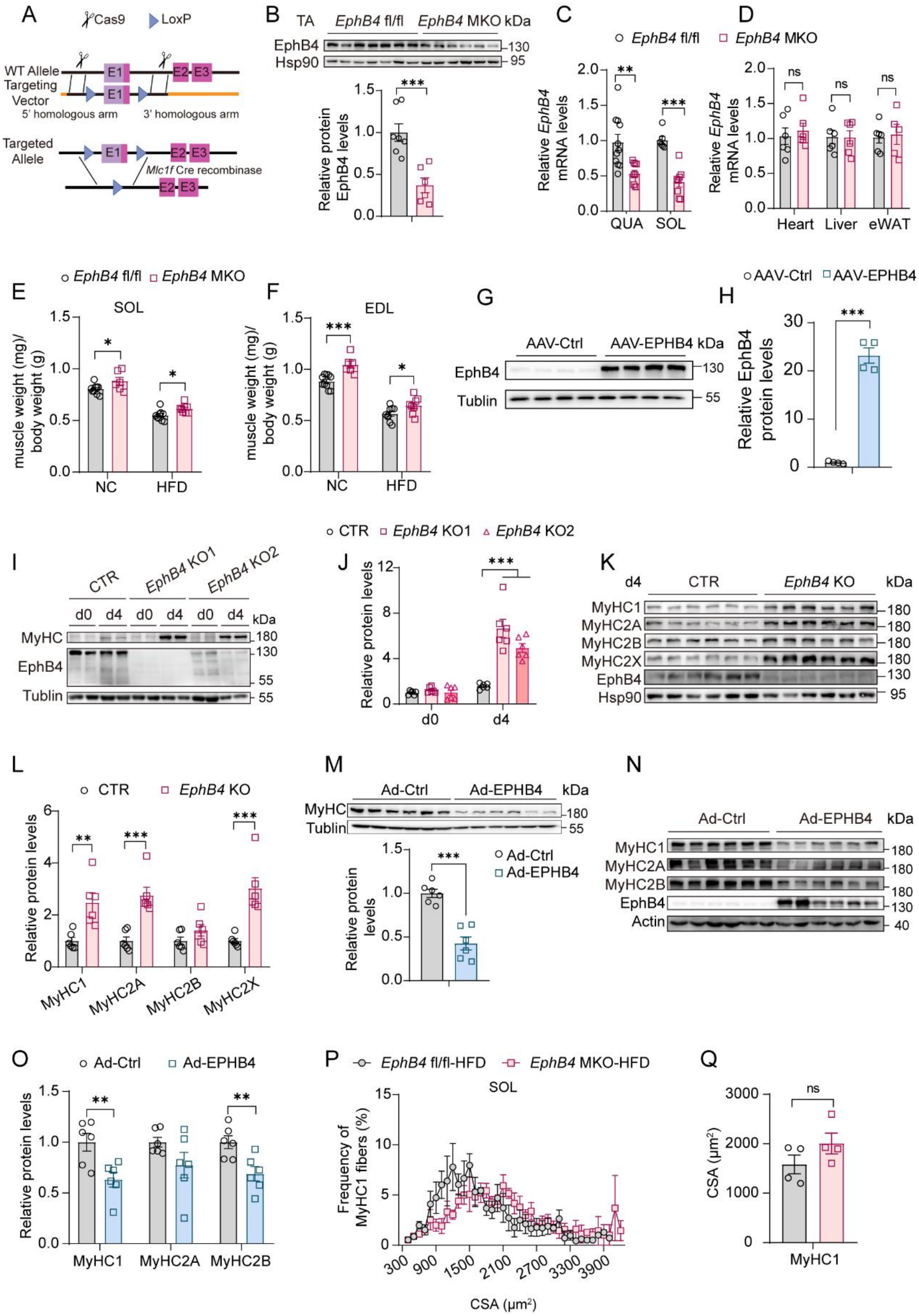
EphB4 regulated muscle mass and myosin heavy chain level. **A**. Schematic of generating skeletal muscle-specific *EphB4* knockout mice using CRISPR-LoxP system. **B**. Western blot and quantitative analysis of EphB4 protein level in TA muscle from 4-week-old NC *EphB4* fl/fl and *EphB4* MKO male mice (n=6-7). **C**. Relative EphB4 mRNA level in QUA and SOL muscle from 4-week-old NC *EphB4* fl/fl and *EphB4* MKO male mice (n=12). **D**. Relative *EphB4* mRNA level in heart, liver and eWAT in 4-week-old NC *EphB4* fl/fl and *EphB4* MKO male mice (n=4-6). **E-F.** Muscle weight/body weight of SOL (**E**), EDL (**F**) in NC (24 weeks) and HFD-fed for 32 weeks *EphB4* fl/fl and *EphB4* MKO male mice in sedentary condition (n=6-8). **G-H.** Western blot (**G**) and quantitative analysis (**H**) of EphB4 protein level in TA muscle in AAV-Ctrl and AAV-EPHB4 male mice (n=4). **I-J.** Western blot (**I**) and quantitative analysis (**J**) of MyHC protein level in C2C12 myoblasts and myotubes differentiated for 4 days from CTR and *EphB4* KO cells (n=2). **K-L.** Different MyHC isoforms protein level in L6 myotubes differentiated for 6 days from CTR and *EphB4* KO cells (n=6). **M.** Western blot and quantitative analysis of MyHC protein level in C2C12 myotubes differentiated for 4 days from AD-Ctrl and AD-EPHB4 cells (n=6). **N-O.** Western blot (**N**) and quantitative analysis (**O**) of MyHC isoforms protein level in C2C12 myotubes differentiated for 4 days from AD-Ctrl and AD-EPHB4 cells (n=6). **P-Q.** Cross-sectional area of MyHC1 myofibers were calculated using ImageJ software. Data are expressed as mean ± SEM. Statistical significance was evaluated using Student’s two-tailed t-test. *p<0.05, **p<0.01, ***p<0.001. eWAT, epididymal white adipose tissue.

**Figure S3.**
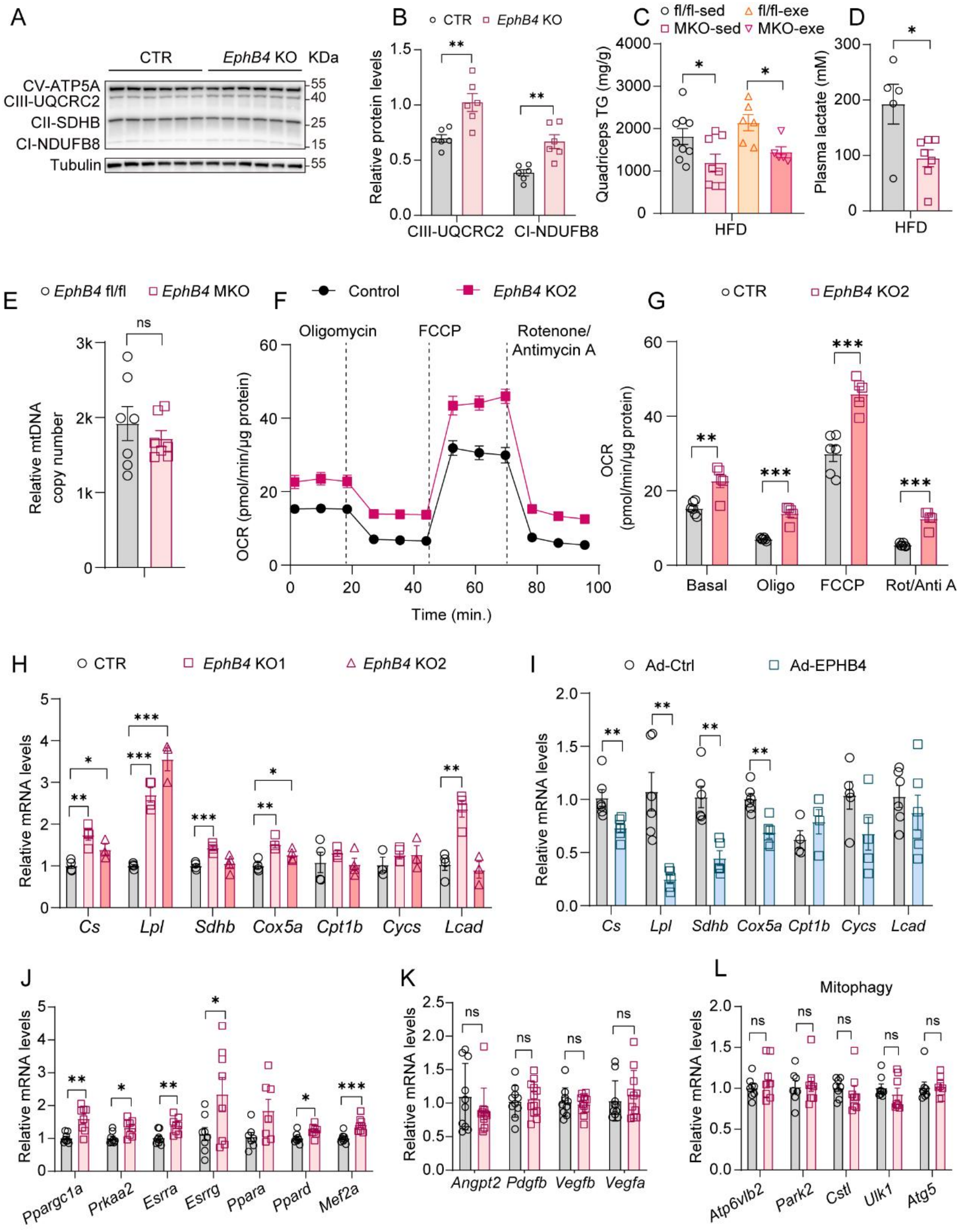
*EphB4* MKO improved oxidative phosphorylation and muscle function-related genes expression. **A-B**. Western blot and quantitative analysis of mitochondrial oxidative phosphorylation (OXPHOS) complex subunits of C2C12 *EphB4* KO myotubes (n=6). **C.** Quadriceps triglyceride levels in HFD-fed for 32 weeks *EphB4* fl/fl and *EphB4* MKO male mice after sedentary behavior or 4-week treadmill exercise training. (n=6-9). **D.** Plasma lactate level in HFD-fed for 24 weeks *EphB4* fl/fl and *EphB4* MKO male mice (n=5-7). **E.** Mitochondrial DNA level normalized to nuclear DNA level in TA muscle from NC (13 weeks) *EphB4* fl/fl and *EphB4* MKO male mice (n=6). **F**-**G**. Oxygen consumption rate (OCR) in C2C12 *EphB4* KO myotubes (line 2) (n=5) (**F**). Baseline OCR and OCR of sequential supplementation with 1.5 μM oligomycin, 1.5 μM FCCP, and 1 μM rotenone/antimycin were determined (n=5) (**G**). **H-I**. qPCR analysis of mitochondrial oxidative phosphorylation-related genes in *EphB4* KO (**H**) or EPHB4-overexpressing (**I**) C2C12 myotubes (n = 4–6). **J**. qPCR analysis of genes related to muscle performance in GAS muscle from 13-week NC *EphB4* fl/fl and *EphB4* MKO male mice (n=8). **K-L**. qPCR results of angiogenesis (**K**) and mitophagy (**L**)-related genes in TA muscle from HFD-fed for 24 weeks *EphB4* fl/fl and *EphB4* MKO male mice (n=8). Data are expressed as mean ± SEM. Statistical significance was evaluated using Student’s two-tailed t-test. *p<0.05, **p<0.01, ***p<0.001.

**Figure S4.**
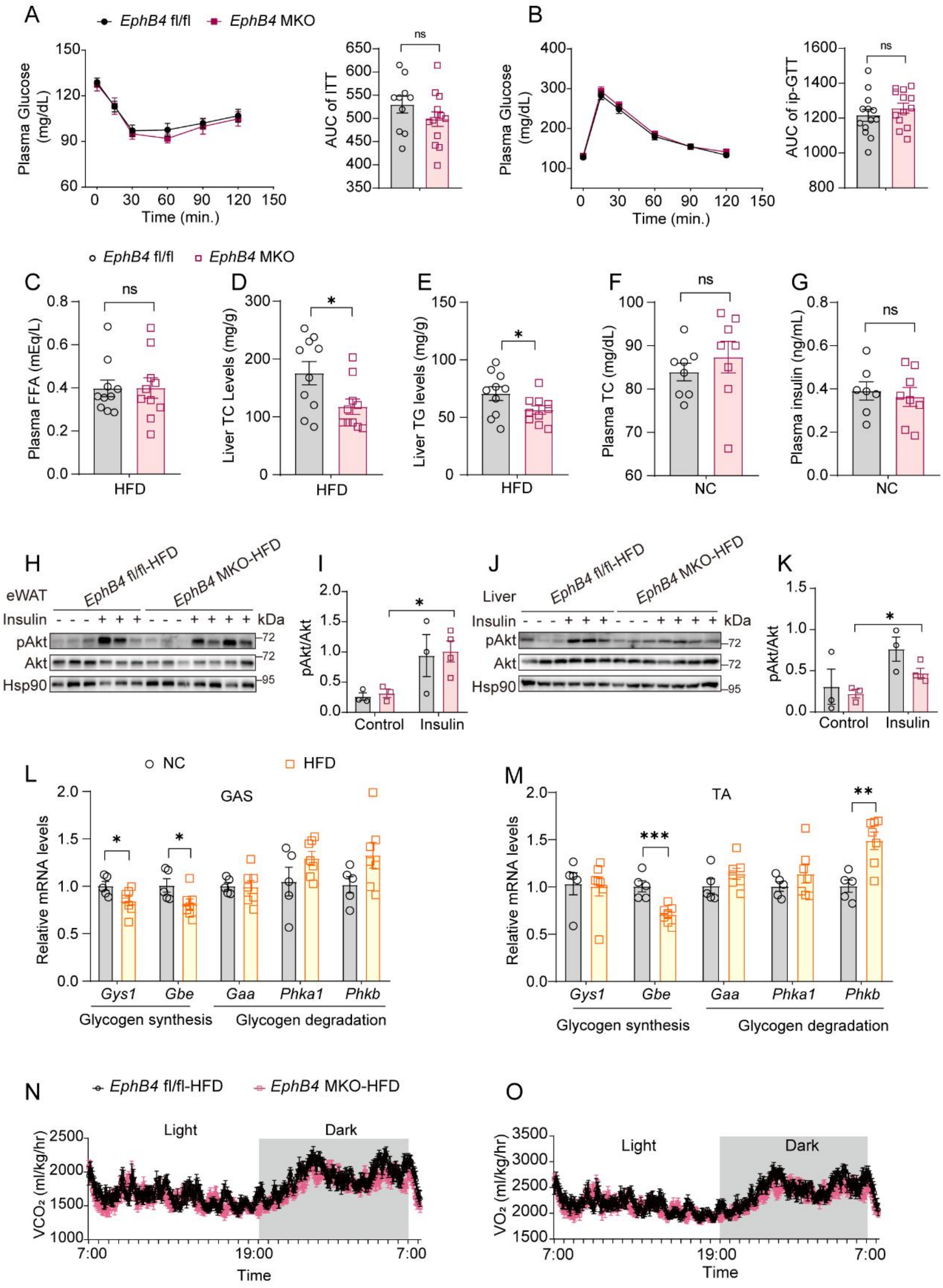
Loss of EphB4 in skeletal muscle had no effect on insulin sensitivity in NC mice. **A-B.** ITT (**A**) and GTT (**B**) in NC *EphB4* fl/fl and *EphB4* MKO male mice (n=8). **C**. Plasma free fatty acid level in HFD-fed for 24 weeks *EphB4* fl/fl and *EphB4* MKO male mice (n=10). **D-E.** Liver total cholesterol (**D**) and triglyceride (**E**) level in HFD-fed for 24 weeks *EphB4* fl/fl and *EphB4* MKO male mice (n=10). **F-G**. Plasma total cholesterol (**F**) and insulin (**G**) level in NC *EphB4* fl/fl and *EphB4* MKO male mice (n=7-8). **H-I.** pAKT/AKT protein level with or without intraperitoneal injection of insulin in eWAT from HFD-fed for 24 weeks *EphB4* fl/fl and *EphB4* MKO male mice (n=3-4). **J**-**K**. pAKT/AKT protein level with or without intraperitoneal injection of insulin in liver from HFD-fed for 24 weeks *EphB4* fl/fl and *EphB4* MKO male mice (n=3-4). **L-M.** mRNA level of genes related glycogen synthesis and glycogen degradation in GAS (**L**) and TA (**M**) muscle from NC and HFD-24W male mice (n=5-6). **N-O**. Carbon dioxide production rate (**N**) and oxygen consumption rate (**O**) of HFD-fed for 20 weeks *EphB4* fl/fl and *EphB4* MKO male mice (n=8). Data are expressed as mean ± SEM. Statistical significance was evaluated using Student’s two-tailed t-test. *p<0.05, **p<0.01.

**Figure S5.**
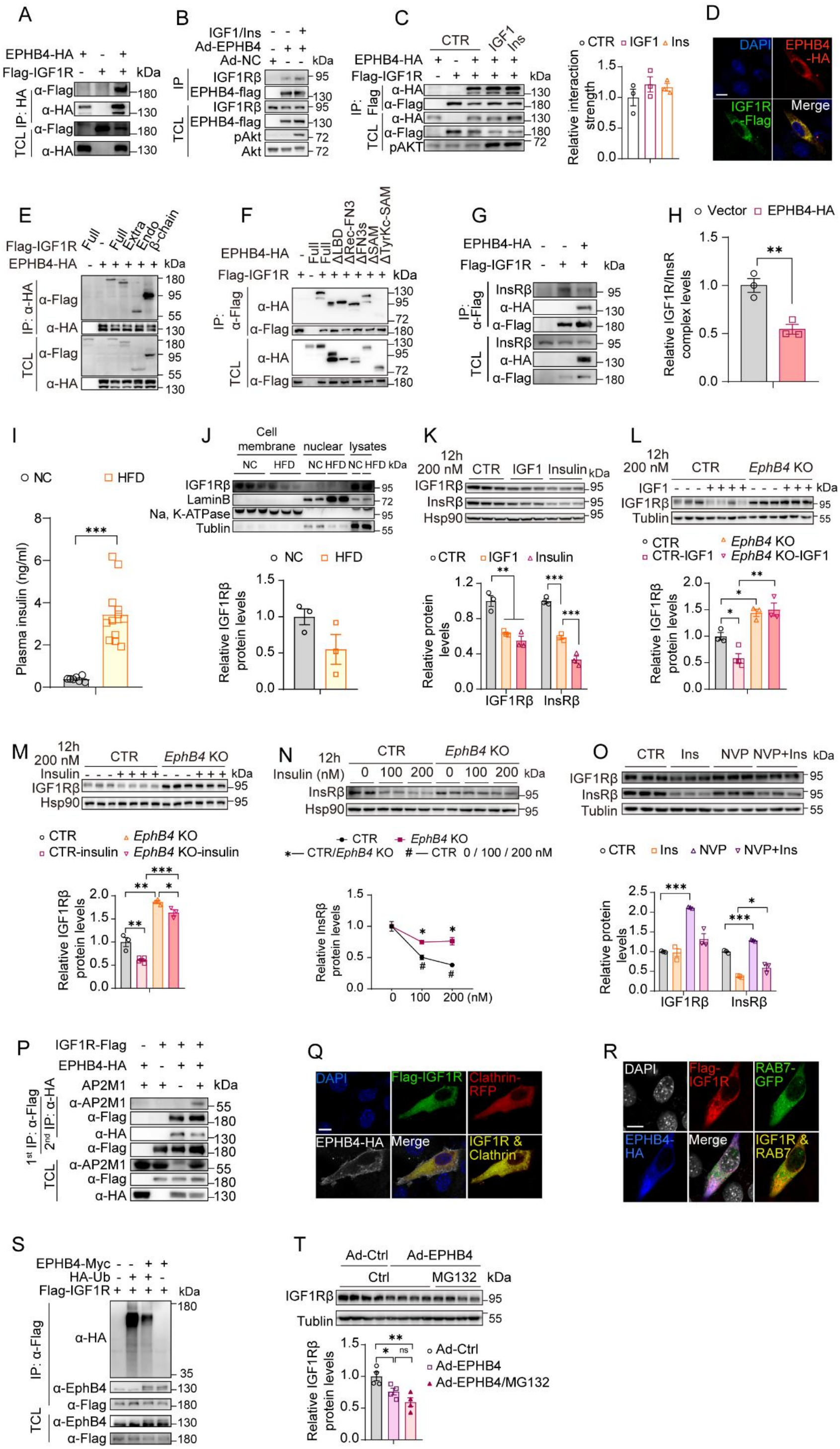
EphB4 promoted IGF1R degradation in muscle. **A.** Co-IP experiment in C2C12 cells transfected EPHB4-HA and Flag-IGF1R plasmids. **B.** Co-IP experiment in C2C12 cells transfected adenovirus expressing control or EPHB4 with 100 nM IGF1 and 100 nM insulin co-stimulation for 30 minutes. **C**. Co-IP experiment and relative interaction strength in C2C12 cells transfected EPHB4-HA and Flag-IGF1R plasmids with 100 nM IGF1 or 100 nM insulin stimulation for 30 minutes (n=3). **D**. Representative immunostaining images in C2C12 cells transfected EPHB4-HA and Flag-IGF1R. **E-F**. Co-IP experiment of truncated EPHB4-HA with Flag-IGF1R and truncated Flag-IGF1R with EPHB4-HA. **G-H**. The endogenous InsRβ level and quantitative analysis in C2C12 cells transfected EPHB4-HA and Flag-IGF1R. **I.** Plasma insulin levels in NC and HFD-24W male mice (n=7-12). **J.** Quadriceps IGF1Rβ protein level in cell membrane, nuclear and lysates from NC and HFD-fed for 24 weeks male mice (n=3). **K.** IGF1Rβ and InsRβ protein level and quantitative analysis of C2C12 myotubes treated with 200 nM IGF1 or 200 nM insulin for 12 hours (n=3). **L-M.** IGF1Rβ protein level and quantitative analysis of C2C12 *EphB4* KO myotubes treated with 200 nM IGF1 (**L**) or insulin (**M**) for 12 hours (n=3). **N.** InsRβ protein level and quantitative analysis of C2C12 *EphB4* KO myotubes treated with 200 nM insulin for 12 hours (n=2). **O.** IGF1Rβ and InsRβ protein level and quantitative analysis of C2C12 myotubes treated by 200 nM insulin or 10 μM NVP-BHG712 or co-stimulation for 12 hours (n=3). **P**. Two-rounds Co-IP experiments in C2C12 cells transfected EPHB4-HA, Flag-IGF1R and AP2M1-Myc. **Q.** Representative immunostaining images in C2C12 cells transfected EPHB4-HA, Flag-IGF1R and RAB7-GFP. **R.** Representative immunostaining images in C2C12 cells transfected Flag-IGF1R, Clathrin-GFP and EPHB4-HA. **S.** IP experiment in C2C12 cells transfected HA-Ubiquitin, EPHB4-HA and Flag-IGF1R plasmids. **T.** 10 μM MG132 treatment for 18 hours in AD-Ctrl and AD-EPHB4 C2C12 myotubes (n=4). Data are expressed as mean ± SEM. Statistical significance was evaluated using Student’s two-tailed t-test. *p<0.05, **p<0.01, ***p<0.001.

**Figure S6.**
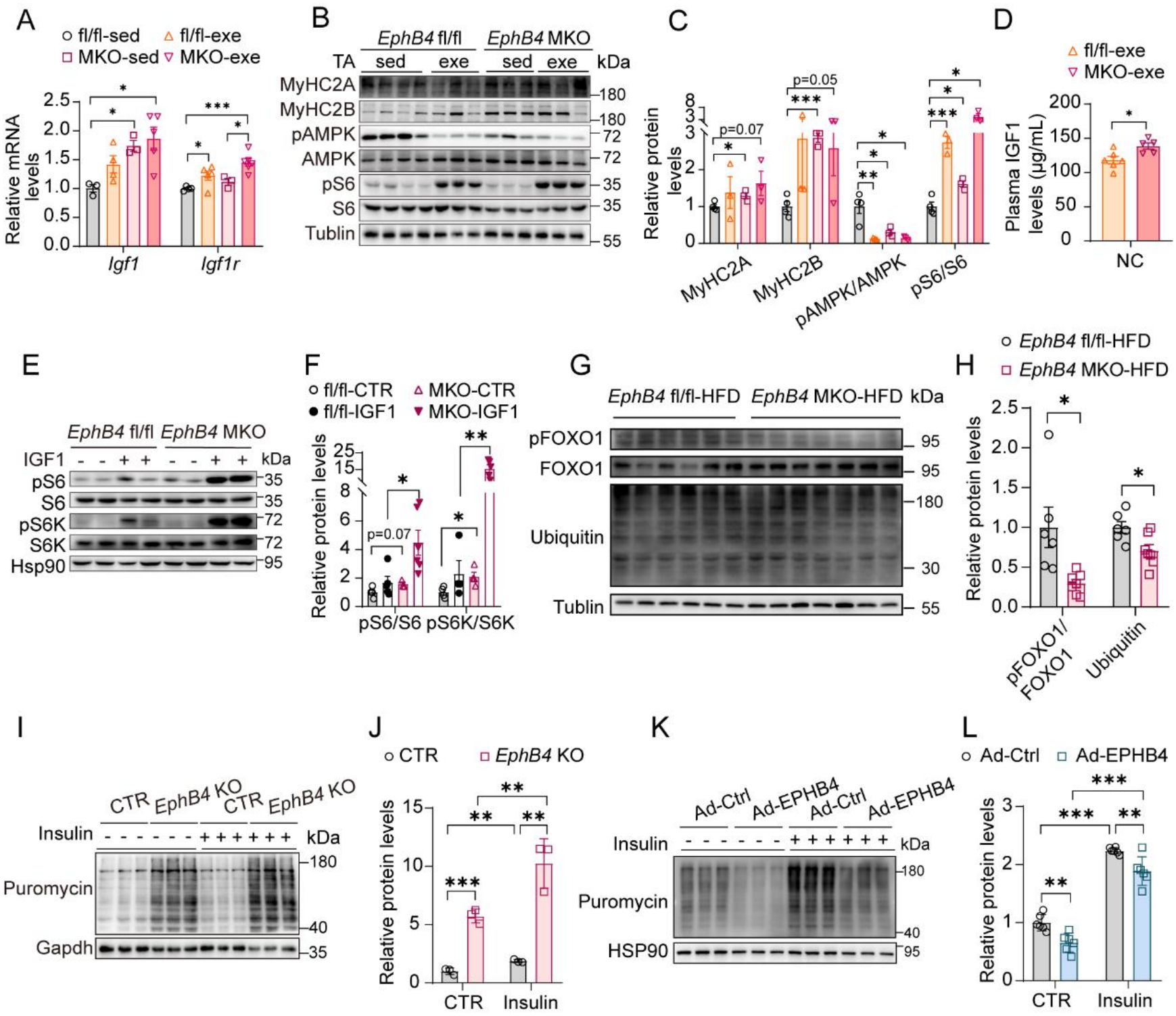
EphB4 regulated muscle protein synthesis through IGF1R. **A**. qPCR analysis of *Igf1* and *Igf1r* gene in TA muscle from 24-week-old NC *EphB4* fl/fl and *EphB4* MKO male mice in sedentary or 4-week treadmill exercise training conditions (n=3-5). **B-C.** Western blot (**B**) and quantitative analysis (**C**) of MyHC isoforms and pAMPK/AMPK and pS6/S6 protein level in TA muscle from NC (24 weeks) *EphB4* fl/fl and *EphB4* MKO male mice after sedentary behavior or 4-week treadmill exercise training (n=3-4). **D.** Plasma IGF1 levels from 24-week-old NC *EphB4* fl/fl and *EphB4* MKO male mice after 4-week treadmill exercise training (n=5-6). **E-F**. pS6/S6 and pS6K/S6K protein level after intraperitoneal injection of IGF1 in TA muscle from 16-week-old NC *EphB4* fl/fl and *EphB4* MKO male mice (n=4-5). **G-H**. Western blot (**G**) and quantitative analysis (**H**) of protein degradation related protein in TA muscles from HFD-fed for 24 weeks *EphB4* fl/fl and *EphB4* MKO male mice (n=6-7). **I-J**. Western blot (**I**) and quantitative analysis (**J**) of puromycin incorporation C2C12 *EphB4* KO myotubes (n=3). **K-L**. Western blot (**K**) and quantitative analysis (**L**) of puromycin incorporation for 30 minutes with or without 100 nM insulin treated for 1 hour in C2C12 myotubes from Ad-Ctrl and Ad-EPHB4 cells (n=6). Data are expressed as mean ± SEM. Statistical significance was evaluated using Student’s two-tailed t-test. *p<0.05, **p<0.01, ***p<0.001.

**Figure S7.**
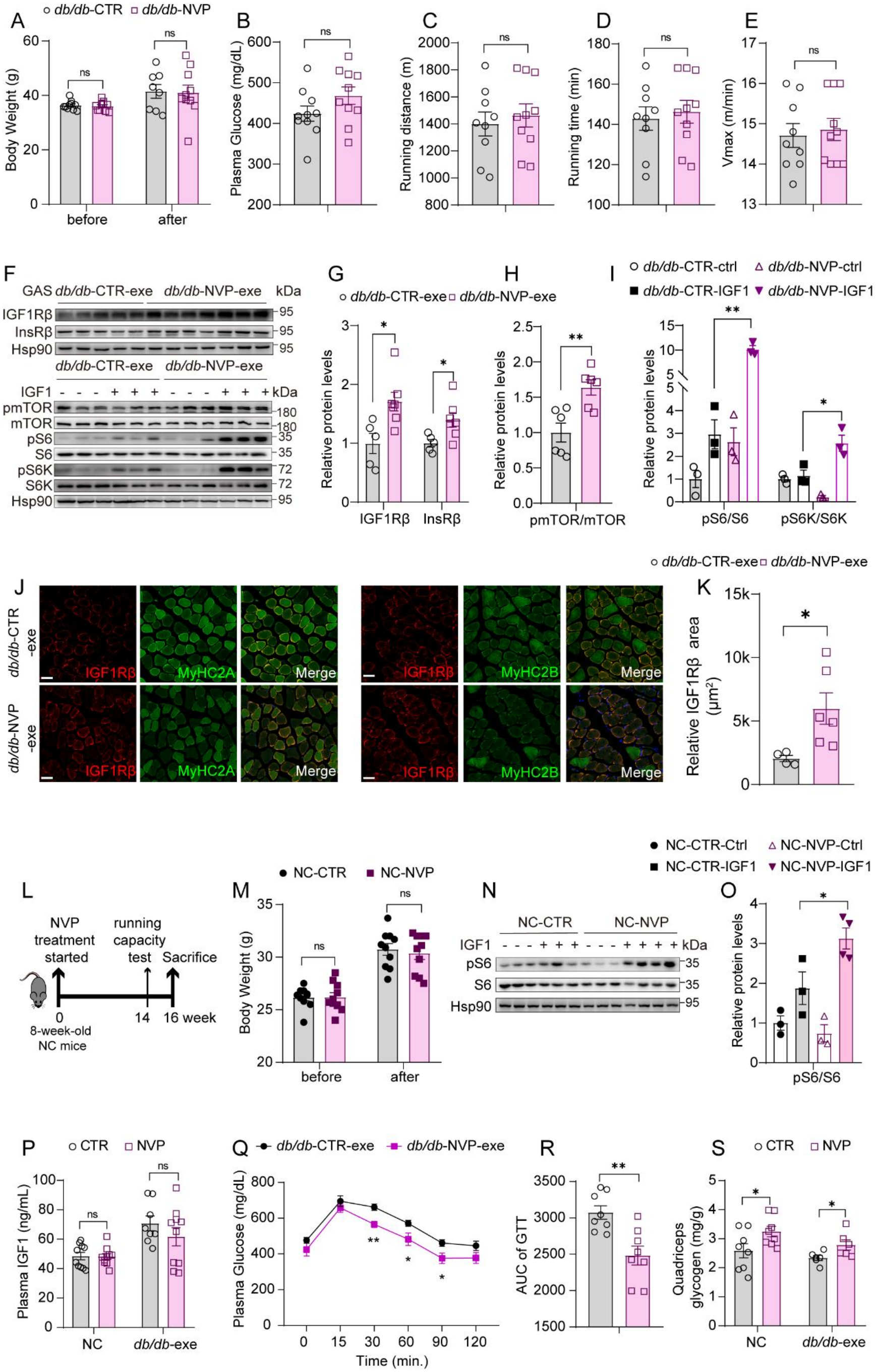
Pharmacological inhibition of EphB4 enhanced muscle IGF1 signaling pathway in NC mice. **A.** Body weight of *db/db* male mice before and after intragastric administration of NVP-BHG712 for 12 weeks. **B.** Plasma glucose level before NVP-BHG712 treatment under feeding conditions of 4-week-old *db/db* male mice. **C-E.** Moderate-intensity treadmill endurance running performance. Running distance (**C**), running time (**D**) and the maximum of velocity (**E**) before NVP-treated 4-week-old *db/db* male mice (n=8-10). **F-I.** Western blot (**F**) and quantitative analysis (**G-I**) of IGF1Rβ and InsRβ and pmTOR/mTOR protein level in GAS muscle from NVP-treated for 12 weeks and treadmill training for 4 weeks 16-week-old *db/db* male mice (n=5-7) and pS6/S6 and pS6K/S6K protein level after intraperitoneal injection of IGF1 protein in GAS muscle from NVP-treated *db/db* mice (n=3). **J-K.** Immunostaining and quantitative analysis of MyHC2A or MyHC2B (green) and IGF1Rβ (red) in GAS muscle from 16-week-old *db/db* mice with NVP treated for 12 weeks and treadmill training for 4 weeks (n=4-6). Scale bar, 50 μm. **L.** Schematic diagram of animal experiments. 8-week-old NC male mice were orally administered vehicle or the EphB4 inhibitor NVP-BHG712 (at a dose of 10 mg/kg body weight) every day for 16 weeks. **M.** Body weight of NC male mice before and after intragastric administration of NVP-BHG712 for 16 weeks. **N-O.** Western blot and quantitative analysis of pS6/S6 and pS6K/S6K protein level after intraperitoneal injection of IGF1 in GAS muscle from NVP-treated for 16 weeks NC male mice (n=3). **P.** Plasma IGF1 level in NC and *db/db* male mice after NVP-treated for 16 or 12 weeks (n=8-10). **Q-R.** Glucose tolerance test and AUC of OGTT in *db/db* male mice after NVP-treated for 11 weeks and treadmill training for 3 weeks. **S.** Quadriceps muscle glycogen level in in NC and *db/db* male mice after NVP-treated for 16 or 12 weeks. Data are expressed as mean ± SEM. Statistical significance was evaluated using Student’s two-tailed t-test. *p<0.05, **p<0.01.

**Figure S8.**
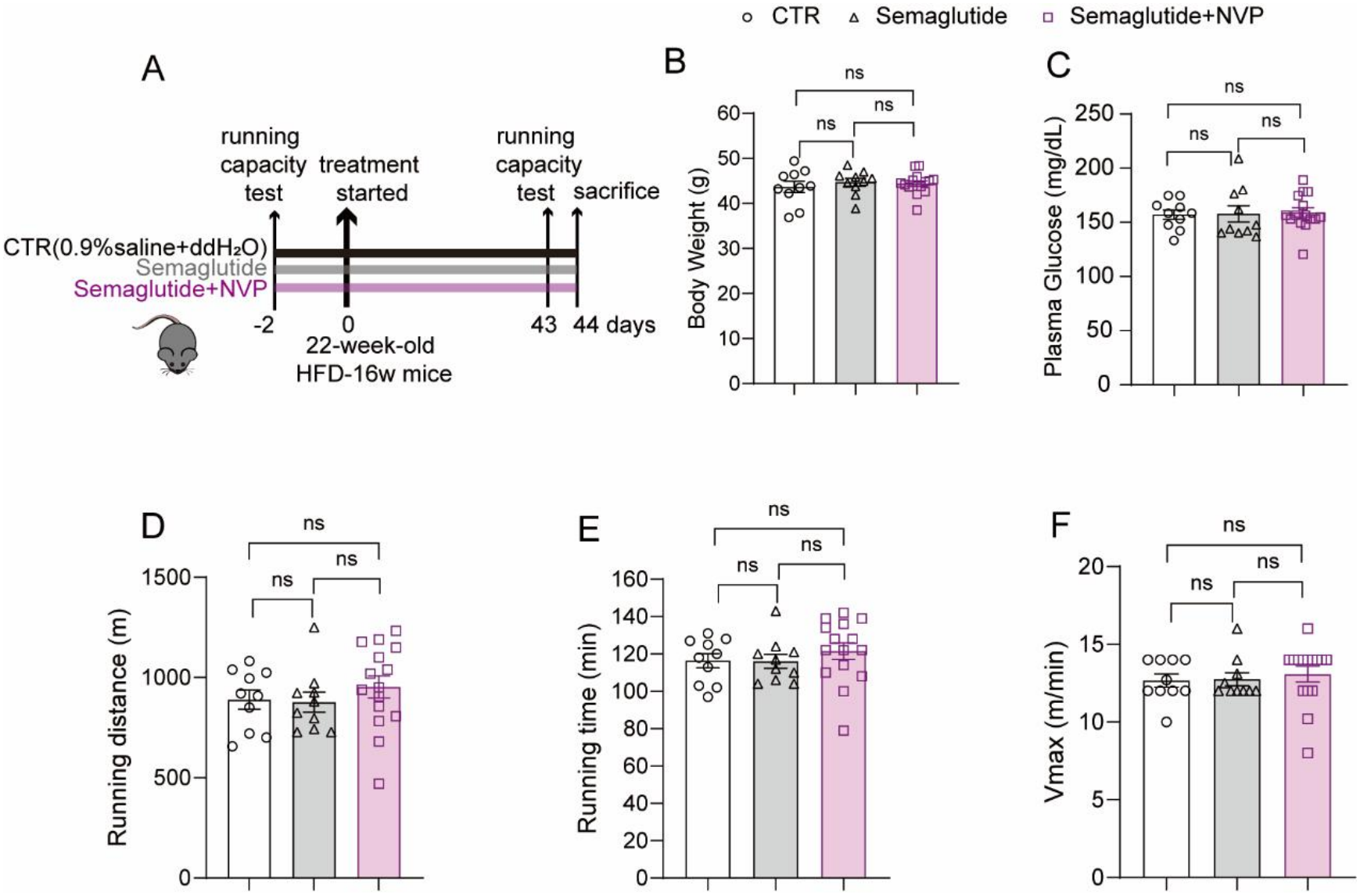
Experimental timeline and baseline parameters of HFD-fed mice before intervention. **A.** Schematic diagram of animal experiments. 22-week-old HFD-16weeks male mice were administered vehicle or semaglutide alone or semaglutide combined with NVP-BHG712 every day for 44 days. **B.** Body weight before semaglutide and NVP treatment of HFD-fed for 16 weeks male mice (n=10-15). **C.** Plasma glucose level before semaglutide and NVP treatment of HFD-fed for 16 weeks male mice (n=10-15). **D-F.** Moderate-intensity treadmill endurance running performance. Running distance (**D**), running time (**E**) and the maximum of velocity (**F**) before semaglutide and NVP treatment of HFD-fed for 16 weeks male mice (n=10-15). Data are expressed as mean ± SEM. Statistical significance was evaluated using Student’s two-tailed t-test. *p<0.05.

